# The influence of Polθ and DNAPK inhibitors on the generation of *BRCA1/2* reversion mutations

**DOI:** 10.64898/2026.12.08.772226

**Authors:** Michael J. Gruet, Dragomir B. Krastev, Lorena Magraner-Pardo, Hui Xiao, Fei Fei Song, Siddhartha Das, Diana Zatreanu, Rachel Brough, Syed Haider, Graeme Smith, Stephen J. Pettitt, Andrew N.J. Tutt, Christopher J. Lord

## Abstract

Reversion mutations that restore *BRCA1* or *BRCA2* (*BRCA1/2*) open reading frames cause clinical resistance to PARP inhibitors (PARPi). As many *BRCA1/2* reversions are deletions flanked by short microhomologies, DNA Polymerase Theta (Polθ)-mediated end joining has been implicated in their formation. This observation has led to the hypothesis that Polθ inhibitors (Polθi) could suppress *BRCA1/2* reversions. After confirming in >300 cancer patients that most *BRCA1/2* reversions are microhomology-associated deletions, we developed an *in vitro* CRISPR–Cas9 approach to assess the impact of Polθi on *BRCA1/2* reversion frequency. This assay showed that although Polθi exposure suppresses the formation of microhomology-associated *BRCA1/2* reversions (supporting a role for Polθ in their aetiology), reversions still occur but emerge as non-microhomology deletions likely caused by non-homologous end joining (NHEJ). Inhibiting the NHEJ kinase DNAPK had the reciprocal effect, increasing microhomology-associated *BRCA1/2* reversions whilst reducing non-microhomology reversion events. These finding suggest that whilst inhibiting one driver of mutagenesis clearly influences the type of *BRCA1/2* reversions that occur, this might not be sufficient to suppress *BRCA1/2* reversion formation *per se*, an observation that has implications for the clinical development of DNA repair inhibitors in cancer.

## INTRODUCTION

Although drugs such as platinum (Pt)-salts or Poly(Adenosine diphosphate Ribose) Polymerase inhibitors (PARPi) that target tumour specific defects in homologous recombination (HR deficiency or HRD) have revolutionised the treatment of HRD breast, ovarian, prostate and pancreatic cancers (*1–3*), resistance to these agents is a significant clinical issue, especially in those with advanced, metastatic, disease (*4–7*). Although several distinct mechanisms of resistance to HRD-targeting drugs have been proposed (*8, 9*), reversion mutations that restore the open reading frame of genes that control homologous recombination are the most commonly observed mechanism of resistance seen in patients (*6, 7, 10–17*). Most reversion mutations are deletions within *BRCA1* or *BRCA2* that either delete the pathogenic frameshift mutation and thus restore the open reading frame of the gene, or are deletions in addition to the pathogenic frameshift mutation which also restore the frameshift of the gene and encode a somewhat functional protein (*10, 17*). For example, from 308 reversion mutations (in a total of 91 patients) associated with either platinum salt or PARPi resistance collated in 2020, 71% (*BRCA1* reversions) and 88% (*BRCA2* reversions) are deletions (*10*). The majority of these deletions are flanked by short regions of DNA sequence microhomology (*10*), a form of mutation often associated with double strand break repair via DNA Polymerase Theta (Polθ)-mediated end joining (TMEJ, also referred to as microhomology-mediated end joining, MMEJ) (*18*). Interestingly, in both *BRCA1* and *BRCA2* mutant cancers, the overall genomic frequency of microhomology-associated deletions is high (*19*) as is expression of the gene encoding Polθ, *POLQ* (*20–23*), perhaps reflecting the fact that in the absence of conservative BRCA1/2-mediated homologous recombination, error-prone DNA repair processes such as TMEJ predominate and contribute to mutagenesis of the cancer genome (*10, 17, 20, 24*). These observations have also led to the idea that Polθ and TMEJ could be responsible for *BRCA1/BRCA2* reversions, and that pharmacological targeting of Polθ could suppress their formation (*20, 25–29*). If addressed, such a hypothesis could have translational impact as drug-like Polθ inhibitors have been discovered (*25, 30–33*), some of which are now undergoing clinical trial assessment (e.g., NCT06077877, NCT06545942, NCT04991480 and NCT05898399) (*34*). Polθ inhibitors replicate BRCA1/2 synthetic lethality identified by genetic perturbation of *POLQ* (*20–23, 25, 26*) and in BRCA1/2 wild type cells, suppress the frequency of microhomology flanked deletions (*35–39*). We therefore set out to test the hypothesis that Polθ small molecule inhibitors could prevent reversions from occurring. We reasoned that establishing whether this was the case could have implications for the interpretation of ongoing clinical trials using Polθ inhibitors and the design of new trials using these agents.

## RESULTS

### Most *BRCA1/2* reversion mutations are deletions flanked by ≥ 2 bp of DNA sequence microhomology

A prior analysis of *BRCA1/2* reversion mutations in 91 cancer patients with either PARP inhibitor or platinum salt resistance indicated that the majority of *BRCA1* or *BRCA2* reversions are deletions (*10*). We updated this analysis, using an expanded analysis of 384 cancer patients with *BRCA1/2* reversion mutations, described in detail in (*40*). This new analysis indicated that 60.4 % of *BRCA1/2* reversions are deletions, the majority of which are flanked by ≥ 2 bp of DNA sequence microhomology (Fig. 1A, B, C). *BRCA1* deletions seen in clinical reversions ranged from 1 to 5826 bp, with a median deletion length of 29 bp. *BRCA2* deletions seen in clinical reversions ranged from 1 to 9946 bp, with a median deletion length of 22 bp. There was no significant difference in the median length of *BRCA1 vs. BRCA2* deletion reversions (Fig. S1). When we examined the reversions that emerged from a commonly occurring founder mutation in *BRCA2* (*10*), *BRCA2* c.5946delT (historically termed *BRCA2* c.6174delT), we found that the majority were deletions (70.2 %, Fig. 1D). The vast majority of these deletion reversions were again microhomology-associated deletions (76 % of all deletion reversions, Fig. 1E-G), consistent with the idea that DNA repair processes such Polθ-mediated end joining (TMEJ), which often generates similar microhomology-flanked deletions, could play a major role in reversion formation.

**Fig. 1.**
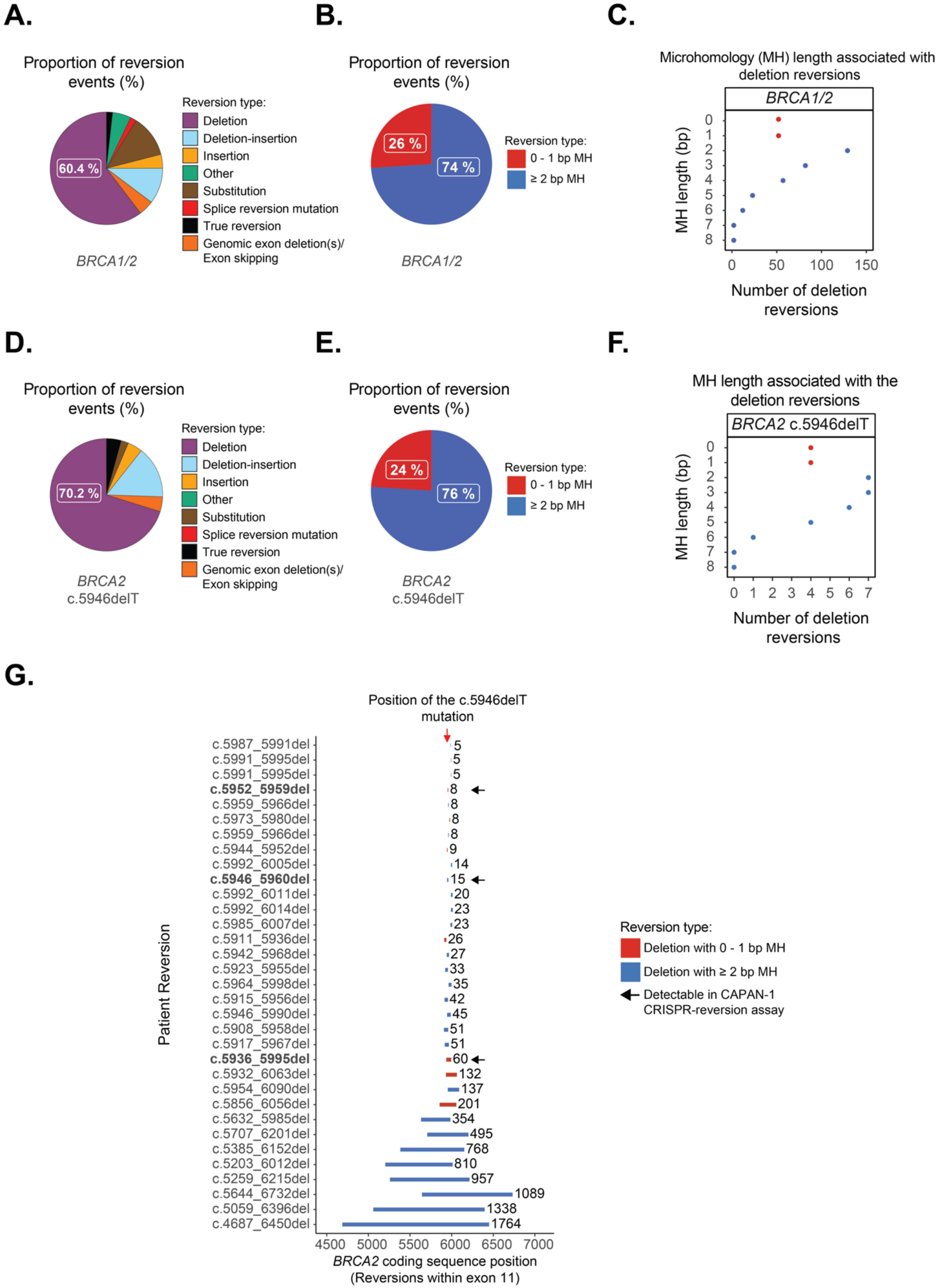
Microhomology usage is common in clinical *BRCA1/2* reversion mutations. (**A**) Pie chart illustrating *BRCA1/2* reversion types from 384 breast, ovarian, prostate or pancreatic cancer patients with either PARPi and/or platinum salt resistance (http://reversions.icr.ac.uk). 60.4 % of reversions are due to deletions. (**B**) Pie chart showing the majority of deletion-based *BRCA1/2* reversions (74 %) are microhomology-flanked (≥ 2 bp). (**C**) Dot plot showing the distribution of microhomology lengths flanking deletion-based *BRCA1/2* reversions. 2 bp microhomology was the most common microhomology length observed. Microhomology associated deletions (≥ 2 bp) and non-microhomology associated deletions (0-1 bp) leading to a reversion are indicated by blue and red dots, respectively. (**D**) Pie chart illustrating reversion types seen in cancer patients with *BRCA2* c.5946delT pathogenic mutation. The majority of reversions (70.2%) are due to deletions. (**E**) Pie chart showing the majority of reversions (76%) due to a deletion associated with the *BRCA2* c.5946delT pathogenic mutation are microhomology-flanked (≥ 2 bp). (**F**) Dot plot showing the distribution of microhomology lengths flanking deletion reversions associated with the *BRCA2* c.5946delT pathogenic mutation. 2-3 bp are the most common microhomology lengths observed in these reversion events. Microhomology associated deletions (≥ 2 bp) and non-microhomology associated deletions (0-1 bp) leading to a reversion are indicated by blue and red dots, respectively. (**G**) Unique deletion reversions seen in 33 different patients with a *BRCA2* c.5946delT pathogenic mutation. 31 different *BRCA2* deletion reversions are shown with the deleted coding sequence shown in the *y* axis and the position of the deletion in the *BRCA2* coding sequence depicted on the *x* axis. All deletion reversions were detected within exon 11 of *BRCA2*. Microhomology associated deletions (≥ 2 bp) and non-microhomology associated deletions (0-1 bp) leading to a reversion are indicated by blue and red lines, respectively. The size of each deletion in bp is listed next to each line. The position of the pathogenic c.5946delT mutation (red arrow) is shown. Several reversions are detectable using our *in vitro* system for assessing CRISPR-generated *BRCA2* reversion mutations (described later in this manuscript) and are highlighted (black arrow). Data from A-G from http://reversions.icr.ac.uk.

Based on the observation that the majority of reversions associated with *BRCA2* c.5946delT were microhomology associated deletions, we designed an *in vitro* system for assessing whether inhibition of Polθ, via small molecule Polθ inhibitors (Polθi), could influence the formation of reversions.

### An *in vitro* system for assessing *BRCA2* reversion mutations

CAPAN-1 pancreatic ductal adenocarcinoma cells possess a *BRCA2* c.5946delT mutant allele. Our prior work showed that when large populations of CAPAN-1 cells (i.e. >100 x 10^6^) are exposed to the PARPi olaparib *in vitro*, most cells die but a number of PARPi resistant subclones emerge, albeit at low frequency, each of which possesses a *BRCA2* reversion that causes PARPi resistance (*11*). These reversions are *BRCA2* intragenic deletions flanked by microhomology, potentially indicative of generation by TMEJ (*11*). We exploited these properties and used CAPAN-1 cells in an *in vitro* CRISPR-Cas9 based experimental system that measured both the reversion frequency after Polθi exposure as well as the reversion DNA sequence; measuring this latter property would allow us to determine by which DNA repair routes reversions might form either in the presence or absence of Polθi. Although naturally occurring *BRCA2* reversions in CAPAN-1 cells do occur, these are rare (see above) and are below a frequency (<1 reversion in 1 x 10^6^ cells) that would allow us to accurately measure potential changes in reversion formation. However, *BRCA2* reversion frequency can be substantially increased by using CRISPR-Cas9 to generate double strand breaks (DSBs) close to the *BRCA2* c.5946delT mutation followed by selection of reverted cells in a high concentration of PARPi (*41*). Using this knowledge, we adapted an approach previously used for studying the effect of DNA repair inhibitors on double strand break (DSB) repair (*35, 36*) and used CRISPR-Cas9 to generate a DSB close to the *BRCA2* c.5946delT mutation in CAPAN-1 cells (to increase reversion frequency) but did this in the presence or absence of small molecule Polθ inhibitors (Fig. 2A, B) to see if these altered the reversion frequency or reversion DNA sequence. To recover cells with *BRCA2* reversion mutations after CRISPR-Cas9 DSB formation and Polθ inhibitor exposure, cells were selected by exposing them to a high concentration (5 μM) of the PARP inhibitor olaparib (Fig. 2A, C), as previously described (*41*).

**Fig. 2.**
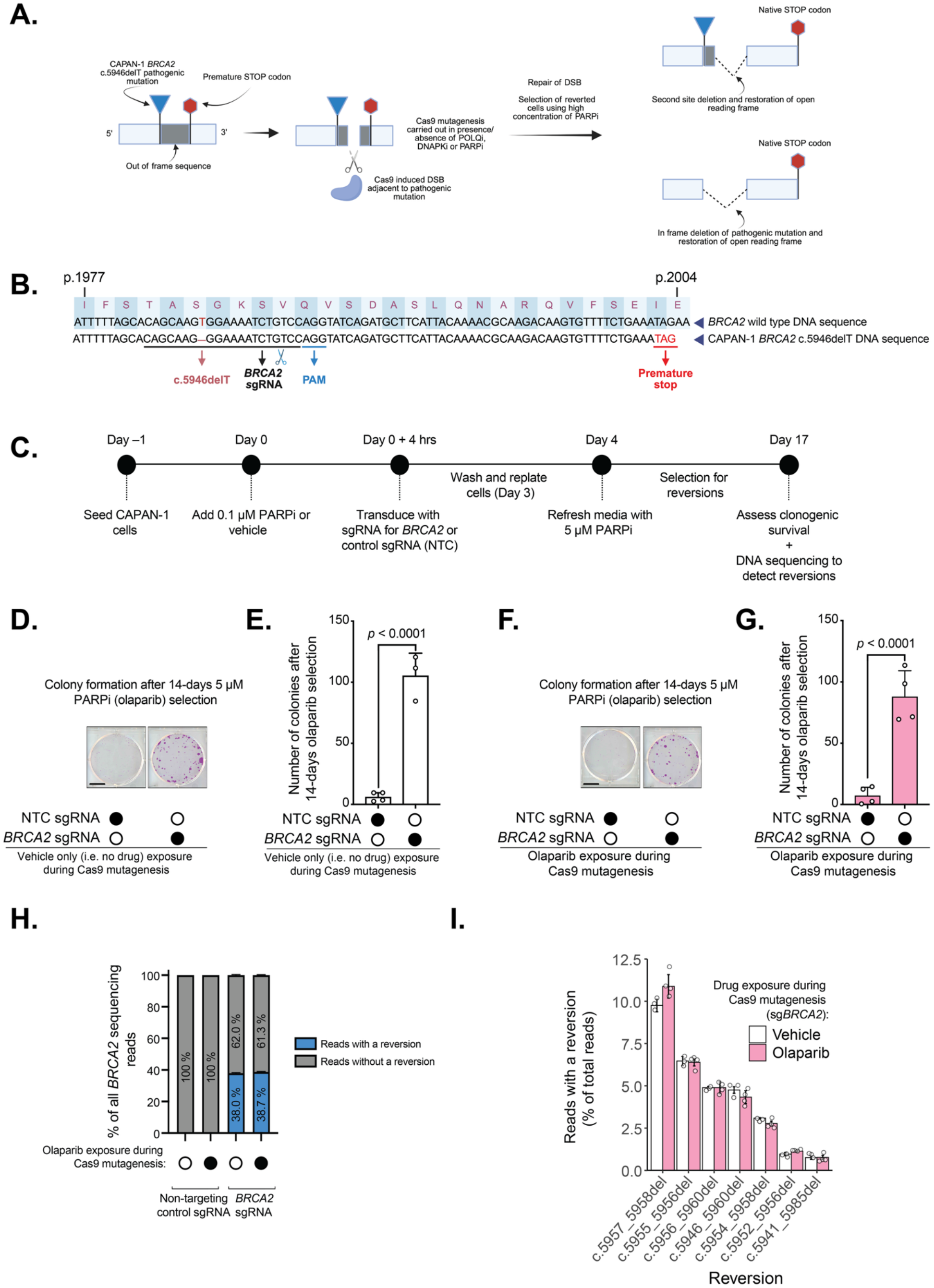
An *in vitro* system for assessing CRISPR-generated *BRCA2* reversion mutations. (**A**) Schematic overview of the *in vitro* system for reversion generation using *BRCA2*^mutant^ CAPAN-1 pancreatic ductal adenocarcinoma cells. Shown left is a schematic of the *BRCA2* nucleotide sequence in CAPAN-1 cells (5’ to 3’). The *BRCA2* c.5946delT mutation causes a frameshift, encoding the out of frame sequence and then a premature STOP codon. As shown in the middle image, CAPAN-1 cells are transfected with a *BRCA2* short guide RNA and Cas9 which creates a double strand break (DSB) 3’ to the c.5946delT mutation. Non-conservative repair of this DSB often restores the native open reading frame, thus reverting *BRCA2* (*41*). By carrying out CRISPR-Cas9 mutagenesis in the presence or absence of Polθ, DNAPK or PARP inhibitors, the effect of these DNA repair enzymes on the generation of reversions can be assessed. Shown right, reverted cells can be selected out from the cell population by subsequently exposing cells to a high concentration of PARPi (5 μM olaparib (*41*)). DNA sequencing of cells that survive PARPi selection can identify reversion events, including those that are deletions that restore the native open reading frame of *BRCA2* (and thus restore use of the native STOP codon) without deleting the pathogenic mutation (i.e. secondary frame shift deletions) and deletions that restore the native open reading frame and include deletion of the pathogenic mutation. (**B**) Schematic of *BRCA2* DNA sequence flanking the *BRCA2* c.5946delT mutation and the position of short guide (sgRNA) used to induce *BRCA2* reversions. Wild type *BRCA2* nucleotide and amino acid sequence is shown, as well as nucleotide sequence for the *BRCA2* c.5946delT mutant allele in CAPAN-1 cells. Position of the *BRCA2* c.5946delT mutation (G–G) is shown, as is the premature stop codon (TAG) caused by this frameshift mutation. The *BRCA2* sgRNA sequence (underlined in black) and associated PAM site (underlined in blue) used to induce reversions are shown. (**C**) Experimental set up used in Fig. 2D-I and Fig. S2C. Prior to and during CRISPR-Cas9 mutagenesis, CAPAN-1 cells were exposed to vehicle or the PARPi olaparib for four days. After this, reverted cells were selected by exposing cells to 5 μM olaparib for 14 days. For additional experimental details see Methods. (**D**) Representative image from the colony forming assay (scale bar = 1 cm) and (**E**) bar chart showing the quantification of colonies detected in CAPAN-1 cells exposed to the drug vehicle (DMSO) during transfection with non-targeting CRISPR sgRNA or a *BRCA2* targeting sgRNA after 14 days selection with 5 μM olaparib. Data shows *BRCA2* sgRNA transfection leads to a significant increase in the formation of colonies that survive PARPi exposure for reversion selection. *p* value calculated by one-way ANOVA with Tukey’s multiple comparisons test. Error bars represent standard deviation (SD) from n = 4 (NTC sgRNA) and n = 3 (*BRCA2* sgRNA) replica experiments. (**F**) Representative image from the colony forming assay (scale bar = 1 cm) and (**G**) bar chart showing the quantification of colonies detected in CAPAN-1 cells exposed to olaparib during transfection with non-targeting CRISPR sgRNA or a *BRCA2* targeting sgRNA after 14 days selection with 5 μM olaparib. *p* value calculated by one-way ANOVA with Tukey’s multiple comparisons test. Error bars represent standard deviation from n = 4 replica experiments. (**H**) Bar chart showing the percentage of *BRCA2* sequencing reads that possess a reversion mutation (blue) in each sample. (**I**) Bar chart showing the relative frequency ((reads with a reversion / total reads) x 100) of commonly detected CRISPR-induced *BRCA2* reversions in cells exposed to vehicle or olaparib prior to and during CRISPR-mutagenesis. Error bars represent SD from n = 3 (*BRCA2* sgRNA with vehicle exposure) or n = 4 (*BRCA2* sgRNA with olaparib exposure) replica experiments. Images in **D.** and **F.** are also shown in Fig. S3A.

We tested this approach by assessing whether CAPAN-1 cells transfected with Cas9 and short guide (sg)RNA targeting *BRCA2* (in the absence of Polθi) caused an increase in reversion mutations. CAPAN-1 cells were transfected with Cas9 and either *BRCA2* or a control (non-targeting) sgRNA (Fig. 2C) and then four days later were then exposed to a high concentration of PARPi (5 μM) for 14 days to select *BRCA2* reverted cells (*41*) (Fig. 2C, Fig. S2A, B). As predicted from prior experiments showing that generation of a DSB close to the *BRCA2* c.5946delT mutation in CAPAN-1 cells causes reversion mutations (*41*), clonogenic survival after CRISPR-Cas9 mutagenesis and 14 days olaparib selection was significantly greater in cells transfected with the *BRCA2* sgRNA than in cells transfected with a control (non-targeting) sgRNA (Fig. 2D, E), an observation that might be expected if *BRCA2* reversions had formed in cells transfected with *BRCA2* sgRNA. To test whether PARPi itself influenced reversion frequency, we repeated the same experiment but now carried out *BRCA2* sgRNA mutagenesis in the presence of a low concentration of olaparib (0.1 μM, drug exposure initiated four hours prior to sgRNA transfection, sufficient to inhibit and trap PARP1 (*42*)), followed, as before, by selection for 14 days in 5 μM olaparib (Fig. 2C). The presence of olaparib during sgRNA mutagenesis did not ostensibly alter the number of PARPi resistant colonies formed after subsequent PARPi selection (Fig. 2F, G, compare to Fig. 2D, E) suggesting the presence of low concentration of olaparib during sgRNA mutagenesis did not contribute to the acquisition of PARPi-resistance.

We recovered DNA from cells that survived 5 μM olaparib selection and used targeted deep sequencing to assess *BRCA2* reversion frequency. As expected, reversion mutations were not detected in CAPAN-1 cells transfected with a non-targeting sgRNA (whether PARPi was present at the point of sgRNA transfection or not, Fig. 2H), whereas in cells transfected with *BRCA2* sgRNA, reversions were seen in 38 % of sequencing reads; this frequency of reversions was not affected by the presence of PARPi during *BRCA2* sgRNA transfection (Fig. 2H), implying that the presence of PARPi at the point of *BRCA2* mutagenesis did not itself alter the reversion frequency. Similar to reversions seen in cancer patients with *BRCA2* mutations (*10*), a variety of different reversions emerged in *BRCA2* c.5946delT mutant CAPAN-1 cells (Fig. 2I). When we analysed the frequencies of the most common individual *BRCA2* reversions (Fig. S2C) these did not differ according to whether cells were exposed to PARPi or not during sgRNA transfection (Fig. 2I), suggesting PARPi exposure during mutagenesis did not grossly alter the spectrum of reversions that emerged. Importantly, several reversion mutations that emerged in patients with a *BRCA2* c.5946delT mutation were also detectable in CAPAN-1 cells when we used CRISPR to induce the formation of *BRCA2* reversion events (Fig. 1G and Fig. S2D, E), suggesting that to some degree the mutagenic approach we used *in vitro* recapitulated observations made in patients with reversions.

### Polθ inhibitors influence the DNA sequence of *BRCA2* reversions but do not prevent their formation

Having confirmed the validity of our *in vitro* system, we assessed, in parallel, the effects of Polθ inhibitors (described below) or NHEJ inhibition mediated by DNAPK inhibition (described later) on *BRCA2* reversions. We used the same experimental process as described above (Fig. 2A-C) but prior to and during CRISPR-Cas9 mutagenesis, exposed CAPAN-1 cells to two different Polθ inhibitors (ART558 (*24, 25*) or ART693), a clinical DNAPK inhibitor AZD7648 (*43*) (described later in this manuscript) or combinations of these drugs with the PARPi olaparib. As Polθ inhibitors show a synergistic or additive effect on *BRCA2* mutant cell survival when used in combination with PARPi (*24, 25*), combining Polθi with PARPi during sgRNA transfection did cause modest reductions in overall clonogenic survival after subsequent 5 μM olaparib selection (Fig. 3A and Fig. S3A, B) but this was not so severe as to prevent an analysis of reversion mutations. In the first instance, we used targeted sequencing of *BRCA2* in cells that survived 5 μM olaparib to assess how Polθi or PARPi exposure during sgRNA transfection altered the repair of the DSBs caused by CRISPR-Cas9. When we used SIQPlotteR (*35, 44*) to determine the type and frequency of different *BRCA2* deletion events that emerged after *BRCA2* mutagenesis (whether these were reversions that restored the *BRCA2* open reading frame or not), we found that in cells exposed to Polθi +/– PARPi during sgRNA transfection: (i) the frequency of large deletions (i.e. defined as ≥ 64 bp) previously associated with TMEJ (*35–39*) was decreased, when compared to cells exposed to either the drug vehicle or PARPi used alone (Fig. 3B, C); (ii) the frequency of microhomology-flanked deletions was decreased (Fig. 3D and Fig. S3C); and (iii) the frequency of small deletions was increased (≤ 63 bp) (Fig. S3D). One explanation for these observations was that, Polθ inhibitor exposure caused a reduction in TMEJ, which tends to produce larger deletions flanked by microhomologies, and a compensatory increase in processes such as NHEJ that generate smaller, non-microhomology associated deletions (*35*). Despite the clear inhibition of microhomology associated deletions in the presence of Polθi, when we specifically looked for reversions (i.e. that subset of *BRCA2* mutations that restored the open reading frame), their relative frequency was not decreased by Polθi (Fig. 3E). When we examined the number of different reversion mutations generated in the presence or absence of Polθi, we also noted that Polθi exposure increased the overall diversity of reversions seen (Fig. 3F and Fig. S4A, B); i.e. although the overall frequency of reversions formed in the presence of Polθi was not dissimilar to those that formed in the absence of these drugs (Fig. 3E), the number of different mutagenic routes taken to restore the *BRCA2* open reading frame increased (Fig. 3F). One interpretation of this observation is that whilst TMEJ might normally be a dominant cause of reversion formation (i.e. many clinical reversions are microhomology flanked deletions), when Polθ is inhibited, processes that generate a more diverse mutagenic spectrum compensate and generate reversions.

**Fig. 3.**
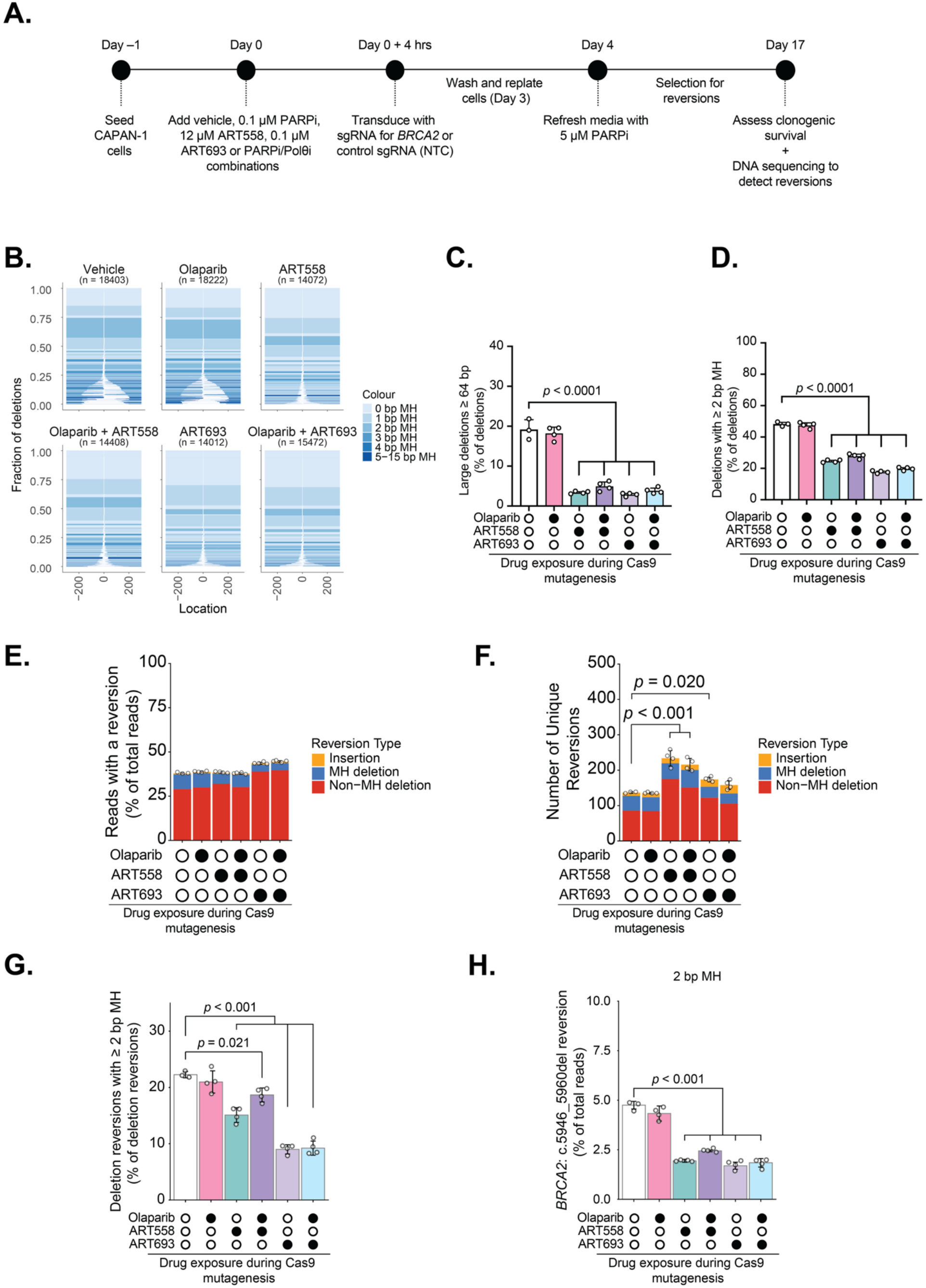
Polθ inhibition alters the sequence context of *BRCA2* reversion mutations. (**A**) Experimental set up used in Fig. 3, Fig. S3 and Fig. S4. Prior to and during CRISPR-Cas9 mutagenesis cells were exposed to vehicle, olaparib, two different Polθ inhibitors (ART558 (*24, 25*) or ART693), or combinations of these drugs with the PARPi olaparib for four days. After this, cells were subject to 14 days selection with 5 μM olaparib to identify PARPi-resistant colonies. For additional experimental details see Methods. (**B**) Tornado plots (*35*) illustrating all deletion events (i.e., including reversions as well as deletions that do not revert *BRCA2*) in cells exposed to indicated drugs during mutagenesis and subsequently selected in olaparib. The height of each coloured bar represents the contribution to the total fraction of deletions (*y* axis). The degree of colouring reflects the extent of microhomology used for deletion formation (see key). Data are plotted relative to the *BRCA2* targeting sgRNA break site (location 0 on the *X* axis) and sorted by deletion size. Data shown are a representative image from one replica in each condition. Exposure to either Polθ inhibitor reduces the size of deletions and reduces the proportion of deletions with longer regions of microhomology. (**C, D**) Bar charts showing the frequency of large deletions (≥ 64 bp, **C**) and microhomology (MH)-deletions (≥ 2 bp MH, **D**) from experiment described in **A**. Error bars represent SD from n = 4 replica experiments (n = 3 for vehicle exposed samples). *p* value calculated by one-way ANOVA multiple comparisons with Tukey’s test. (**E**) Bar chart showing the quantification of the relative frequency of reads with a reversion in each condition. Exposure to ART558 prior to reversion selection had no influence on the relative frequency of reads with a reversion. The proportion of reversions due to an insertion (yellow), microhomology-deletion (blue) or non-microhomology deletion (red) are also shown. Error bars represent SD from n = 4 replica experiments (n = 3 for vehicle exposed samples). *p* value comparisons of all groups were calculated by one-way ANOVA multiple comparisons with Tukey’s test but non-significant. (**F**) Bar chart showing the quantification of the number of unique reversion mutations detected in each condition. Exposure to ART558 or ART693 prior to reversion selection increases the number of unique reversion mutations that are detectable. The mean number of reversions due to an insertion (yellow), microhomology-deletion (blue) or non-microhomology deletion (red) are also shown. Error bars represent SD from n = 4 replica experiments (n = 3 for vehicle exposed samples). *p* values were calculated by one-way ANOVA multiple comparisons with Tukey’s test. (**G**) Bar chart showing ∼ 20 % of CRISPR-induced *BRCA2* deletion reversions are microhomology-flanked (≥ 2 bp) following vehicle exposure. A significant decrease in microhomology usage can be observed in samples that were exposed to ART558 or ART693 prior to reversion selection. Error bars represent SD from n = 4 replica experiments (n = 3 for vehicle exposed samples). *p* value calculated by one-way ANOVA multiple comparisons with Tukey’s test. A bar chart showing the distribution of microhomology lengths flanking CRISPR-induced *BRCA2* reversion events occurring via deletions can be found in Fig. S4C. (**H**) Bar chart showing the relative frequency of the *BRCA2* c.5946_5960del (2 bp MH) reversion mutation in each condition. *BRCA2* c.5946_5960del was the most abundant CRISPR-induced *BRCA2* reversion mutation detectable that is flanked by sequence microhomology. Exposure to ART558 or ART693 during mutagenesis suppresses the formation of this microhomology-associated reversion mutation. Error bars represent SD from n = 4 replica experiments (n = 3 for vehicle exposed samples). *p* value calculated by ANOVA multiple comparisons with Tukey’s test.

When we assessed microhomology usage in reversions formed in the presence of Polθi, we found that the percentage of deletion reversions flanked by ≥ 2 bp of microhomology was significantly decreased when cells were exposed to ART558 or ART693 during sgRNA transfection (Fig. 3G), again consistent with Polθi suppressing TMEJ driven reversions. When we examined the relative frequency of the most abundant microhomology associated deletion reversion, *BRCA2* c.5946_5960del (a deletion flanked by 2 bp of microhomology that is detected in patients, Fig. 2I and Fig. S2D, E), we observed a significant decrease in the formation of this microhomology-associated reversion following exposure to ART558 or ART693 (Fig. 3H). Interestingly, the relative frequency of deletion reversions flanked by 0 bp of microhomology increased in the presence of Polθi (Fig. S4C). This suggested that when TMEJ is suppressed, processes such as NHEJ might compensate to generate reversions that are not flanked by microhomology.

### DNAPK inhibitors influence the DNA sequence of *BRCA2* reversions but do not block their formation

As Polθi exposure still resulted in *BRCA2* reversions but altered their DNA sequence towards what could be NHEJ-driven events, we assessed whether inhibiting the NHEJ kinase DNAPK with a clinical DNAPK inhibitor, AZD7648 (*43*), might have the reverse effect on reversion formation (Fig. 4A). When we exposed cells to AZD7648 alone or in combination with olaparib during sgRNA transfection, as per Polθi exposure, this also led to a reduction in clonogenic survival after subsequent PARPi selection, but again, not to the extent that this precluded reversion analysis (Fig. S5A, B). When we used targeted sequencing to assess the landscape of all of the *BRCA2* mutations that had been selected by subsequent PARPi selection, whether these were reversions or not. We found that: (i) the frequency of larger (≥ 64 bp) *BRCA2* deletions was increased in cells exposed to AZD7648 (used on its own or in combination with olaparib) (Fig. 4B, C); (ii) the frequency of small deletions (≤ 63 bp) was reduced (Fig. S5C); (iii) the frequency of microhomology-flanked deletions was increased (Fig. 4D and Fig. S5D); and (iv) a decrease in 1 bp insertions was observed (Fig. 4E). These observations were consistent with the idea that exposure to the DNAPK inhibitor led to a reduction in NHEJ-related repair events (consistent with prior data (*35, 39*)) and an increase in TMEJ-mediated mutations in *BRCA2*.

**Fig. 4.**
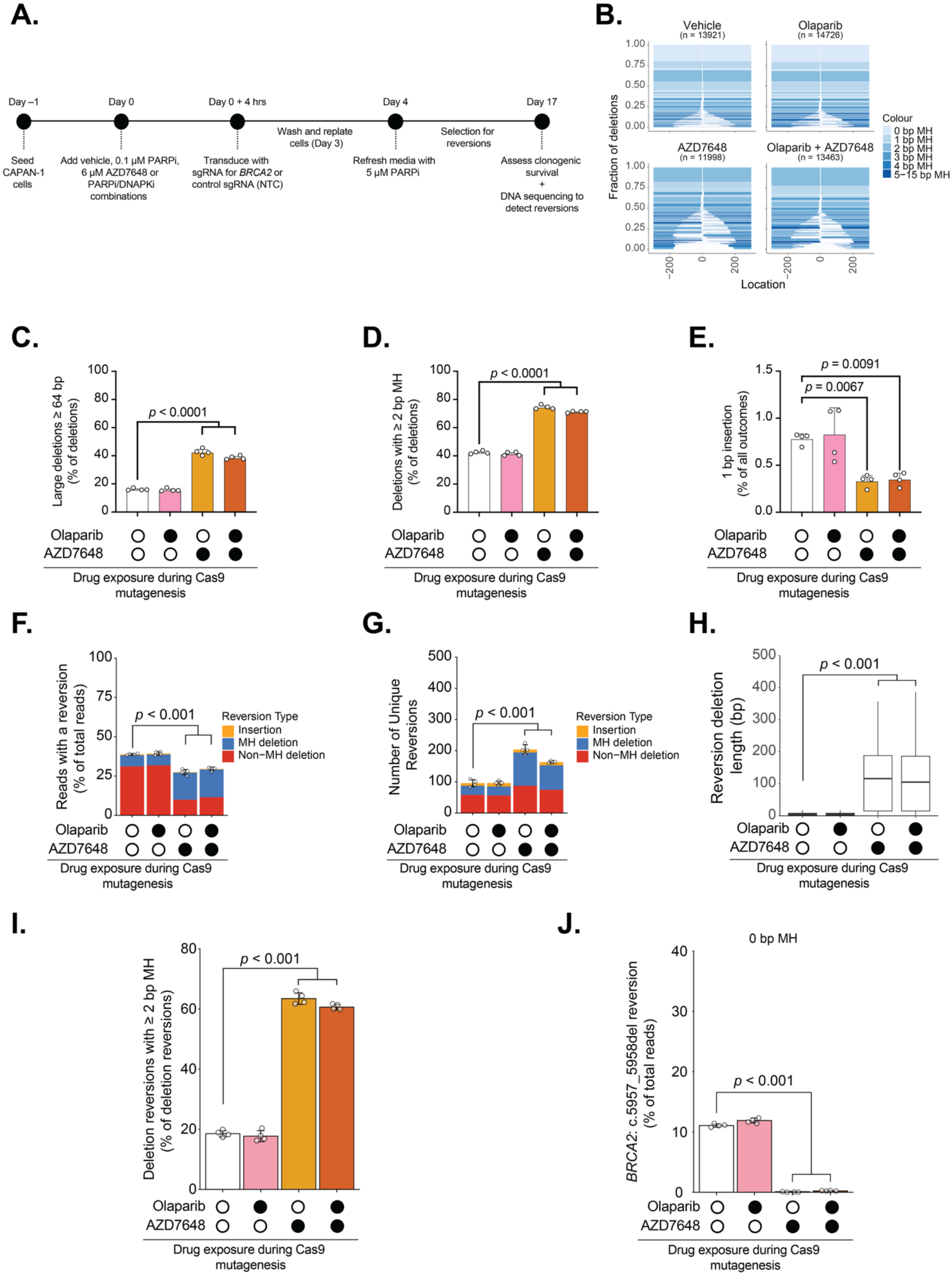
DNAPK inhibition alters the sequence context of *BRCA2* reversions and reduces their relative frequency. (**A**) Experimental set up used in Fig. 4, Fig. S5 and Fig. S6. Prior to and during CRISPR-Cas9 mutagenesis cells were exposed to vehicle, olaparib, the DNAPK inhibitor AZD7648 (*43*), or olaparib used in combination with AZD7648 for four days. After this, cells were subject to 14 days selection with 5 μM olaparib to identify PARPi-resistant colonies. For additional experimental details see Methods. (**B**) Tornado plots (*35*) illustrating all deletion events (i.e., including reversions as well as deletions that do not revert *BRCA2*) in cells exposed to indicated drugs during mutagenesis and subsequently selected in olaparib. The height of each coloured bar represents the contribution to the total fraction of deletions (*y* axis). The degree of colouring reflects the extent of microhomology used for deletion formation (see key). Data are plotted relative to the *BRCA2* targeting sgRNA break site (location 0 on the *X* axis) and sorted by deletion size. Data shown are a representative image from one replicate in each condition. Data demonstrates that exposure to the DNAPK inhibitor increases the number of large deletions and the proportion of deletions with longer regions of microhomology. (**C, D**) Bar charts showing the frequency of large deletions (≥ 64 bp, **C**) and microhomology (MH)-deletions (≥ 2 bp MH, **D**) from experiment described in **A**. Error bars represent SD from n = 4 replica experiments. *p* value calculated by one-way ANOVA multiple comparisons with Tukey’s test. (**E**) Bar chart showing 1 bp insertions (NHEJ-dependent DSB repair outcome) are significantly decreased by exposure to AZD7648 during mutagenesis. Error bars represent SD from n = 4 replica experiments. *p* value calculated by ANOVA multiple comparisons with Tukey’s test. (**F**) Bar chart quantifying the relative frequency of reads with a reversion in each condition. Exposure to AZD7648 prior to reversion selection significantly decreases the relative frequency of reversions. The proportion of reversions due to an insertion (yellow), microhomology-deletion (blue) or non-microhomology deletion (red) are also shown. Error bars represent SD from n = 4 replica experiments. *p* value calculated by ANOVA multiple comparisons with Tukey’s test. (**G**) Bar chart showing the quantification of the number of unique reversion mutations detected in each condition. Exposure to AZD7648 prior to reversion selection increases the number of unique reversion mutations that are detectable. The mean number of reversions due to an insertion (yellow), microhomology-deletion (blue) or non-microhomology deletion (red) are also shown. Error bars represent SD from n = 4 replica experiments. *p* values were calculated by one-way ANOVA multiple comparisons with Tukey’s test. (**H**) Box plots illustrating the length (bp) of reversions due to a deletion are increased in samples exposed to AZD7648. For each box, the centre line represents the median, the box boundaries define the 25^th^ and 75^th^ percentiles, and the whiskers define the lower and upper extremes. *p* values were calculated by ANOVA multiple comparisons with Tukey’s test. (**I**) Bar chart showing ∼ 20 % of CRISPR-induced *BRCA2* deletion reversions are microhomology-flanked (≥ 2 bp) following vehicle exposure. A significant increase in microhomology usage can be observed in samples that were exposed to AZD7648 prior to reversion selection. Error bars represent SD from n = 4 replica experiments. *p* values calculated via one-way ANOVA multiple comparisons with Tukey’s test. A bar chart showing the distribution of microhomology lengths flanking CRISPR-induced *BRCA2* reversion events occurring via deletions can be found in Fig. S6C. (**J**) Bar chart showing the relative frequency of the *BRCA2* c.5957_5958del (0 bp MH) reversion mutation in each condition. *BRCA2* c.5957_5958del was the most abundant CRISPR-induced *BRCA2* reversion mutation detectable. Exposure to AZD7648 during mutagenesis significantly reduced the formation of this non-microhomology associated reversion mutation. Error bars represent SD from n = 4 replica experiments. *p* values calculated via one-way ANOVA multiple comparisons with Tukey’s test.

When we specifically looked for reversions, we found that their relative frequency was modestly but significantly reduced by prior DNAPK inhibitor exposure (Fig. 4F). When we examined the number of different reversion mutations generated, we also noted that DNAPK inhibitor exposure increased the overall diversity of reversions seen (Fig. 4G and Fig. S6A, B). As per the prior analysis of all *BRCA2* mutations (see above), the *BRCA2* reversions that emerged after DNAPK inhibitor exposure tended to be deletions with a larger deletion length (Fig. 4H). In addition, the frequency of deletion reversions associated with ≥ 2 bp microhomology increased in the presence of DNAPK inhibitor (Fig. 4I and Fig. S6C). AZD7648 exposure also decreased the percentage of deletion reversions flanked by 0-1 bp of microhomology (Fig. S6C). For example, when we examined the relative frequency of the most abundant non-microhomology associated deletion reversion, *BRCA2* c.5957_5958del (flanked by 0 bp of microhomology) (Fig. 2I and Fig. S2D), we observed a significant decrease in the formation of this reversion following exposure to AZD7648 (Fig. 4J). Taken together these data suggested when NHEJ is suppressed, processes such as TMEJ compensate to generate reversions that are flanked by ≥ 2 bp of microhomology.

Taken together with our prior Polθ inhibitor experiments, this data established reciprocal relationships between the effect of either Polθ or DNAPK inhibition on *BRCA2* reversion formation (Fig. S7): whilst inhibiting Polθ clearly suppressed the emergence of reversions formed by TMEJ, a compensatory shift towards reversions that form via other routes, such as NHEJ occurs. Conversely, inhibiting DNAPK suppressed NHEJ-driven reversions but drove a reciprocal increase in what are likely to be TMEJ-driven reversion events. One obvious hypothesis that emerges from this conclusion would be that simultaneous inhibition of both DNAPK and Polθ limits the routes available for reversion formation and thus suppresses their emergence. However, when we carried out experiments where cells were exposed to both ART693 (Polθ inhibitor) and AZD7648 (DNAPK inhibitor), we found that even low concentration combinations were toxic in non-tumour epithelial cells (Fig. 5A), as they were in CAPAN-1 cells (Fig. 5B-D). This observation was consistent with prior reports showing that combined inactivation of DNAPK and Polθ causes lethality in normal, homologous recombination proficient cells (*45, 46*). This suggested that even though combined DNAPK and Polθ inhibition might theoretically prevent or suppress *BRCA2* reversion formation, it might be challenging to deliver such a combination therapy without targeting normal cells.

**Fig. 5.**
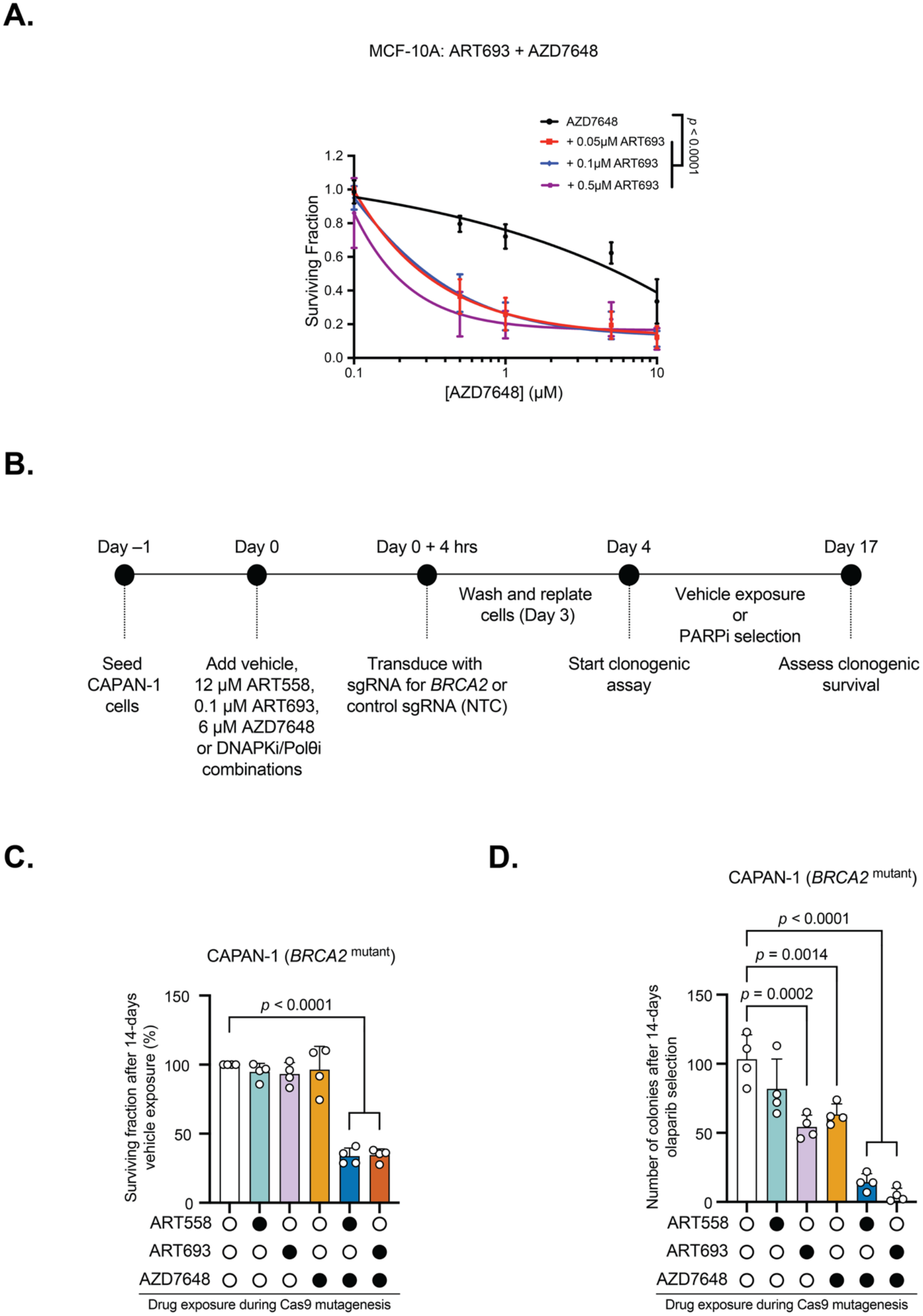
Combined inhibition of Polθ and DNAPK is cytotoxic. (**A**) 10-day dose-response survival curve from non-tumour breast epithelial MCF-10A cells exposed to ART693 and AZD7648. ART693 (0.05 μM, 0.1 μM or 0.5 μM) and AZD7648 (0.1-10 μM) were simultaneously titrated in combination. Data are the mean ± SD from n = 3 replica experiments. Statistical significance was calculated via two-way ANOVA multiple comparisons with Šídák’s test. (**B**) Schematic representation of the assessment of clonogenic survival in CAPAN-1 cells after drug exposure, CRISPR-Cas9 mutagenesis and 14-days growth in the drug vehicle, DMSO, or after 14-days PARPi selection. (**C**) Bar chart showing the quantification of the colony formation assay of CAPAN-1 (*BRCA2*^mutant^) cells transfected with a *BRCA2* targeting sgRNA. Prior to and during CRISPR-Cas9 mutagenesis cells were exposed to vehicle, ART558, ART693, AZD7648 or DNAPK inhibitor (AZD7648) in combination with either Polθ inhibitor. Cells were then cultured for 14 days in the drug vehicle, DMSO, before clonogenic survival was assessed. Data demonstrates that combined inhibition of Polθ and DNAPK reduces colony formation after 14-days growth in the drug vehicle, DMSO. Error bars represent SD from n = 4 replica experiments. *p* value calculated by ANOVA multiple comparisons with Tukey’s test. (**D**) Bar chart showing the quantification of the colony formation assay of CAPAN-1 (*BRCA2*^mutant^) cells transfected with a *BRCA2* targeting sgRNA. Prior to and during CRISPR-Cas9 mutagenesis cells were exposed to vehicle, ART558, ART693, AZD7648 or DNAPK inhibitor (AZD7648) in combination with either Polθ inhibitor. Cells were then cultured for 14 days in 5μM of olaparib, before clonogenic survival was assessed. Data demonstrates that combined inhibition of Polθ and DNAPK can significantly reduce the number of colonies that survive PARPi exposure for reversion selection. Data are the mean ± SD from n = 4 replica experiments. Statistical significance was calculated via one-way ANOVA multiple comparisons with Tukey’s test.

### Polθ and DNAPK inhibitors influence the DNA sequence of *BRCA1* reversions but do not prevent their formation

BRCA1 and BRCA2 have distinct roles in the DNA damage response (*47–49*), and it has been suggested *BRCA1* mutant cells may use a wider range of DNA repair pathways to acquire reversion mutations when compared to *BRCA2*-mutant cells (*10*). Considering this, we designed a similar *in vitro* system for assessing whether inhibition of Polθ or DNAPK could influence the formation of reversions that emerge in a tumour cell line with a deleterious *BRCA1* mutation. SUM149 triple negative breast cancer cells possess a *BRCA1* c.2169delT mutant allele (Fig. 6A). We used CRISPR-Cas9 to generate a DSB close to the *BRCA1* c.2169delT mutation in SUM149 cells (*41*), and carried out CRISPR-Cas9 mutagenesis in the presence of Polθ or DNAPK inhibitors (Fig. 6B and Fig. S8A, B) to see if this altered the reversion frequency or reversion DNA sequence. As expected (*41*), clonogenic survival after CRISPR-Cas9 mutagenesis and 14 days olaparib selection was greater in cells transfected with the *BRCA1* sgRNA than in cells transfected with a control (non-targeting) sgRNA (Fig. S8C), an observation consistent with reversion formation. Similar to *BRCA2* mutant CAPAN-1 cells, when we exposed SUM149 cells to Polθ inhibitor during sgRNA transfection, this also led to a reduction in clonogenic survival after subsequent PARPi selection, but again, not to the extent that this precluded reversion analysis (Fig. S8C, D). Exposure to the DNAPK inhibitor during sgRNA transfection, led to a large reduction in clonogenic survival after subsequent PARPi selection (Fig. S8C, D) even though DNAPK inhibitor exposure without PARPi selection had limited effects (Fig. S8E, F).

**Fig. 6.**
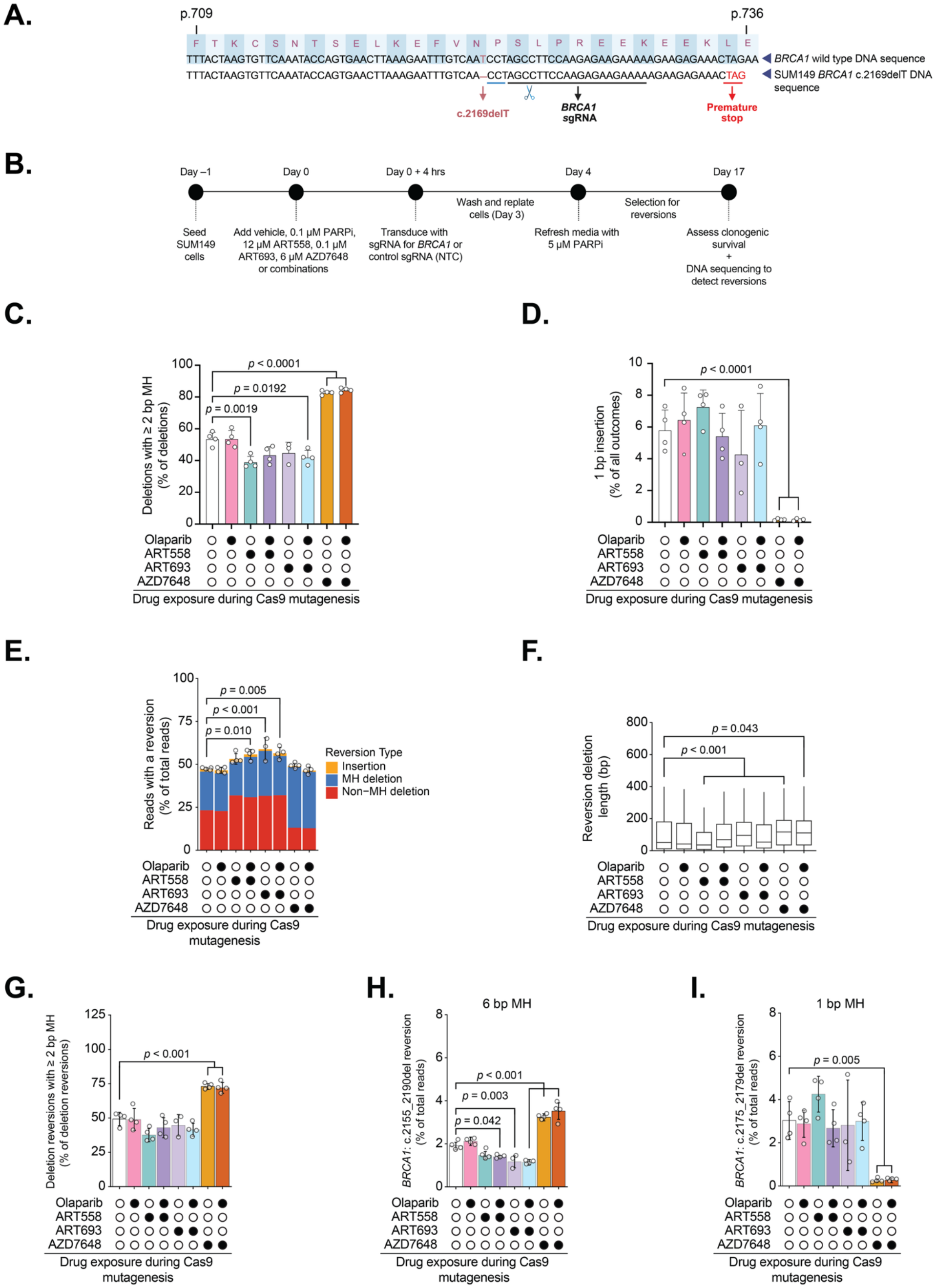
Polθ and DNAPK inhibition alters the sequence context of *BRCA1* reversion mutations. (**A**) Schematic of the *BRCA1* DNA sequence flanking the *BRCA1* c.2169delT mutation and the position of short guide (sgRNA) used to induce *BRCA1* reversions. The wild type *BRCA1* nucleotide and amino acid sequence is shown, as well as the nucleotide sequence for the *BRCA1* c.2169delT mutant allele in SUM149 (*BRCA1*^mutant^) cells. The position of the *BRCA1* c.2169delT mutation (A–C) is shown, as is the premature stop codon (TAG) caused by this frameshift mutation. The *BRCA1* sgRNA sequence (underlined in black) and associated PAM site (underlined in blue) used to induce reversions are shown. (**B**) Experimental set up used in Fig. 6, Fig. S8C-D, Fig. S9 and Fig. S10. Prior to and during CRISPR-Cas9 mutagenesis cells were exposed to vehicle, olaparib, two different Polθ inhibitors (ART558 (*24, 25*) or ART693), the DNAPK inhibitor AZD7648 (*43*), or combinations of these drugs for four days. After this, cells were subject to 14 days selection with 5 μM olaparib to identify PARPi-resistant colonies. For additional experimental details see Methods. (**C**) Bar charts showing the frequency of microhomology (MH)-deletions (≥ 2 bp MH) from the experiment described in **B**. Error bars represent SD from n = 4 replica experiments (n = 3 for ART693 exposed samples). *p* value calculated by one-way ANOVA multiple comparisons with Tukey’s test. **(D)** Bar chart showing 1 bp insertions (NHEJ-dependent DSB repair outcome) are significantly decreased by exposure to the DNAPK inhibitor during mutagenesis. Error bars represent SD from n = 4 replica experiments (n = 3 for ART693 exposed samples). *p* value calculated by ANOVA multiple comparisons with Tukey’s test. **(E)** Bar chart showing the quantification of the relative frequency of reads with a reversion in each condition. The proportion of reversions due to an insertion (yellow), microhomology-deletion (blue) or non-microhomology deletion (red) are also shown. Error bars represent SD from n = 4 replica experiments (n = 3 for ART693 exposed samples). *p* value comparisons of all groups were calculated by one-way ANOVA multiple comparisons with Tukey’s test. (**F**) Box plots illustrating the length (bp) of reversions due to a deletion are increased in samples exposed to the DNAPK inhibitor. For each box, the centre line represents the median, the box boundaries define the 25^th^ and 75^th^ percentiles, and the whiskers define the lower and upper extremes. *p* values were calculated by ANOVA multiple comparisons with Tukey’s test. (**G**) Bar chart showing ∼ 50 % of CRISPR-induced *BRCA1* deletion reversions are microhomology-flanked (≥ 2 bp) following vehicle exposure. A significant increase in microhomology usage can be observed in samples exposed to the DNAPK inhibitor. Error bars represent SD from n = 4 replica experiments (n = 3 for ART693 exposed samples). *p* value calculated by one-way ANOVA multiple comparisons with Tukey’s test. A bar chart showing the distribution of microhomology lengths flanking CRISPR-induced *BRCA1* reversion events occurring via deletions can be found in Fig. S10B. (**H**) Bar chart showing the relative frequency of the *BRCA1* c.2155_2190del (6 bp MH) reversion mutation in each condition. *BRCA1* c.2155_2190del was the most abundant CRISPR-induced *BRCA1* reversion mutation detectable that is flanked by sequence microhomology. Exposure to ART558 or ART693 during mutagenesis suppresses the formation of this microhomology-associated reversion mutation. The relative frequency of *BRCA1* c.2155_2190del was increased in samples exposed to the DNAPK inhibitor. Error bars represent SD from n = 4 replica experiments (n = 3 for ART693 exposed samples). *p* value calculated by ANOVA multiple comparisons with Tukey’s test. (**I**) Bar chart showing the relative frequency of the *BRCA1* c.2175_2179del (1 bp MH) reversion mutation in each condition. *BRCA1* c. 2175_2179del was the most abundant CRISPR-induced *BRCA1* reversion mutation detectable. Exposure to DNAPK inhibitor during mutagenesis significantly reduced the formation of this non-microhomology associated reversion mutation. Error bars represent SD from n = 4 replica experiments (n = 3 for ART693 exposed samples). *p* values calculated via one-way ANOVA multiple comparisons with Tukey’s test.

We used targeted sequencing to assess all *BRCA1* mutations that emerged after PARPi selection, whether these were reversions or not. As in *BRCA2* mutant cells, in *BRCA1* mutant cells exposed to Polθi during sgRNA transfection, the frequency of deletions flanked by 3-8 bp of DNA sequence microhomology was decreased (Fig. 6C and Fig. S9A, B), and there was an increase in deletions flanked by 0-1 bp of DNA sequence microhomology (Fig. S9B). Conversely, in SUM149 cells exposed to DNAPKi during sgRNA transfection, the frequency of microhomology-flanked deletions was increased (Fig. 6C and Fig. S9A, B), there was a decrease in deletions flanked by 0-1 bp of DNA sequence microhomology (Fig. S9B) and a decrease in 1 bp insertions (Fig. 6D). We therefore concluded that the Polθ inhibitor led to a reduction in TMEJ-mediated repair events and an increase in NHEJ-mediated mutations in SUM149 cells, whereas DNAPK inhibition had the reverse effect.

When we specifically looked for reversions, their relative frequency was not decreased by either Polθ or DNAPK inhibitors (Fig. 6E). As was observed in CAPAN-1 cells (Fig. 4H), the *BRCA1* reversions that emerged after DNAPK inhibitor exposure tended to be deletions with a larger deletion length (Fig. 6F), consistent with the idea that TMEJ is being upregulated when NHEJ is impaired. In addition, when we assessed microhomology usage in reversions formed in the presence of DNAPKi we found: (i) the percentage of deletion reversions flanked by ≥ 2 bp of microhomology was increased (Fig. 6G) and there was a proportional decrease in deletion reversions flanked by 0-1 bp of microhomology (Fig. S10B); (ii) the relative frequency of the most abundant microhomology associated deletion reversion, *BRCA1* c.2155_2190del, increased (Fig. 6H and Fig. S10A); and (iii) the relative frequency of the most abundant non-microhomology associated deletion reversion, *BRCA1* c.2175_2179del, decreased (Fig. 6I and Fig. S10A). Taken together, these data suggested when NHEJ is suppressed, processes such as TMEJ compensate to generate *BRCA1* reversions that are flanked by ≥ 2 bp of microhomology. By comparison, when we assessed microhomology usage in reversions formed in the presence of Polθi we found the reverse: (i) the percentage of deletion reversions flanked by 3-8 bp of microhomology was decreased and there was a proportional increase in deletion reversions flanked by 1 bp of microhomology (Fig. 6G and Fig. S10B); and (ii) the relative frequency of the most abundant microhomology associated deletion reversion, *BRCA1* c.2155_2190del, decreased (Fig. 6H and Fig. S10A). These observations were consistent with the observations made in CAPAN-1 (*BRCA2*^mutant^) cells, confirming a reciprocal relationship between the effect of either Polθ or DNAPK inhibition on *BRCA1* reversion formation (Fig. S7).

## DISCUSSION

Here, we describe efforts to understand how inhibiting druggable DNA repair proteins such as Polθ or DNAPK might influence the frequency or type of *BRCA1/2* reversion mutations that otherwise cause resistance to either PARPi or platinum salts. Our rationale for assessing this was that a large fraction of *BRCA1/2* reversions seen in cancer patients with either PARPi or platinum salt resistance are deletions flanked by regions of DNA sequence microhomology, suggesting that mutagenic processes that generate such events, including TMEJ, could play a major part in their aetiology. Following this logic, Polθ inhibition has been proposed as an approach to prevent *BRCA1/2* reversions (*20, 25–29*), but until now this has not been experimentally assessed. Here, by examining reversion events that emerge either in the presence or absence of Polθ inhibitor, it is clear that Polθ inhibition does not wholly suppress reversion formation but drives reversions to emerge via different mutagenic routes; in our particular experimental system, reversions emerged as deletions that lack flanking microhomology, reminiscent of the increased use of NHEJ. Conversely, when we inhibited the major NHEJ kinase, DNAPK, *BRCA1/2* reversions predominantly emerged as microhomology flanked deletions. Taken together, this suggests a reciprocal relationship between the major double strand break repair pathways in *BRCA1/2* reversion formation: although TMEJ might play the major role in reversion formation, when TMEJ is suppressed, reversions form by NHEJ. Conversely, when NHEJ is inhibited, TMEJ provides the ability of a *BRCA1/2* allele to revert (Fig. S7). In principle, combined TMEJ/NHEJ inhibition might restrict both of these major routes of reversion formation, but to be clinically applicable, such combinatorial approaches need to be well tolerated with minimal deleterious effects on normal tissue. Our data (Fig. 5A, C) indicated that combined DNAPK and Polθ inhibition was toxic in non-tumour epithelial cells as well as in tumour cells, consistent with CRISPR-screens that show that genetic inactivation of both *POLQ* and *PRKDC* (DNAPK) causes synthetic lethality in HR-proficient cells (*45*) and the observation that genetic inactivation of both *Polq* and *Ku70* leads to a severe proliferative defect in MEFs (*46*), suggesting that simultaneous targeting of both Polθ and DNAPK might not be tolerable in normal tissue. Even if a well-tolerated Polθ plus DNAPK inhibitor combination treatment approach could be derived, it is possible that additional processes might still generate reversion mutations. For example, where extensive microhomology is present on either side of a DNA double strand break, single-strand annealing (defective in BRCA1 defective cells but not in those with *BRCA2* mutations (*18*)) could still in principle enable reversion formation.

Our *in vitro* system uses a Cas9 generated DSB to stimulate the formation of reversions. This approach generates reversions that are either identical to reversions seen in cancer patients with *BRCA1/2* mutations (Fig. 1G) or reversions that have structural similarities to those seen in cancer patients (i.e. are deletions flanked by tandem repeat sequences) (Fig. 1B, Fig. 3G and Fig. 6G). This suggests that the *in vitro* system does, to some degree, model events that occur in cancer patients. We should however acknowledge that the approach of using Cas9 generated DSBs to stimulate reversions might not reflect *all* natural drivers of reversion. For example, although the DNA sequences of reversions hints that these are the result of non-conservative DSB repair, and thus presumably have DSBs as part of their aetiology, we cannot discount the possibility that other DNA lesions also make a contribution, such as lesions that when processed, eventually form DSBs in *BRCA1/2* defective tumour cells, such as interstrand crosslinks, abasic sites, single strand DNA gaps, oxidative lesions or indeed any other impairment to the replication fork that in *BRCA1/2* defective tumour cells would normally result in the formation of DSBs (*50*).

We do note that the inability of Polθ inhibitors to prevent reversions should not necessarily imply that combinations of Polθ inhibitors with PARPi could not hold therapeutic value. For example, when tested in pre-clinical models, PARP inhibitor/Polθ inhibitor combinations have synergistic effects in *BRCA2* mutant tumours but not in homologous recombination proficient cells (*25, 30, 51*). This suggests a therapeutic window might be achieved with a PARP inhibitor/Polθ inhibitor combination and that this might allow sustained anti-tumour responses to be achieved with a reduced dose of PARPi (*52*). Whilst this combination might not prevent the eventual formation of reversion mutations, combined PARP inhibitor/Polθ inhibitor treatment might still deliver more prolonged anti-tumour responses and thus be of true benefit to patients, a hypothesis currently being tested in clinical trials (*34*).

We do also note that our data be viewed within the limitations and biases of any pre-clinical experimental assessment of mutation formation. For example, in order to detect the maximal number of reversions in each experiment, we used high-depth sequencing of small amplicons (447 bp and 457 bp) around the *BRCA1/2* pathogenic mutation sites, as opposed to, using low depth sequencing of a larger region of *BRCA1/2*; in doing so we might have underestimated reversion outcomes that result in deletions larger than these amplicons (*35*). However, a prior analysis of clinical reversion mutations showed that the vast majority are < 100 bp deletions close to the pathogenic mutation (*10*) suggesting that our approach of high-depth sequencing of a small amplicon around the *BRCA1/2* pathogenic mutation site is valid. Secondly, for the purposes of scale, our analysis focused on a single *BRCA1* and *BRCA2* pathogenic mutation (albeit mutations known to revert via microhomology associated deletions similar to those seen clinically) and it is thus possible that the precise *BRCA1/2* mutation might have a bearing on whether Polθ inhibitor suppresses reversion frequency or not.

One perhaps previously underappreciated mechanism of reversion is via exon skipping. For example, alternative splicing of *BRCA1* in the absence of genetic reversion has been associated with resistance to treatment (*53*). In addition, a small number of cases (for example 4.4 % of *BRCA1/2* reversions described in (*40*), Fig. 1A) appear to be driven by genetic deletions that are predicted to cause exon skipping events. Whilst such events are rare, these would not necessarily be events that we would have detected in our *in vitro* experiments, given we used targeted DNA sequencing around the pathogenic mutation site to identify reversions. As we cannot detect such events, we cannot exclude the possibility that interventions such as DNAPK or Polθ inhibition could have an influence on their formation or not.

In the coming years, clinical trials assessing the efficacy of PARPi/Polθ inhibitor combinations (e.g., NCT06077877, NCT06545942, NCT04991480 and NCT05898399) (*34*) might provide clarity on the whether drug-like Polθ inhibitors, when used alone or combined with PARPi provide beneficial outcomes for cancer patients. For example, in October 2025 the first data disclosure for the DNA polymerase θ inhibitor, ART6043, as monotherapy and in combination with olaparib, was reported (*54*). However, at the time of writing, the influence of PARPi/Polθ inhibitor combinations on reversion mutations has not been reported. Our intention is that when reversion mutations are assessed in these trials, the data provided in this work is used as a guide to rationalise whether the use of Polθ inhibitors does or does not prevent or delay the formation of reversions.

## MATERIALS AND METHODS

### Cell lines

CAPAN-1 (*BRCA2*^mutant^) and MCF-10A cells were obtained from ATCC. SUM149PT (*BRCA1*^mutant^) (HUMANSUM-0003004) were obtained from BioIVT/Asterand. CAPAN-1.B2.S (*BRCA2*^reverted^) and SUM149.B1.S (*BRCA1*^reverted^) cells were used as described previously (*11*). All cells were cultured according to the supplier’s instructions, STR typed to confirm their identity and regularly tested to confirm they were mycoplasma-free.

### Small-molecule inhibitors

Olaparib (#S1060) and ART558 (#S9936) were obtained from Selleck Chemicals. AZD7648 was obtained from MedChemExpress (#HY-111783). ART693 (ART6978) was provided by Artios. Stock solutions of inhibitors were prepared in DMSO and stored at - 20°C.

### Cell survival assays

For cell survival assays using CAPAN-1 and SUM149 cells, 1,000 cells were seeded per well in 24-well plates (Corning). The following day, cells were exposed to olaparib or the drug vehicle, DMSO for 14 (CAPAN-1) or 10 continuous days (SUM149) with media and drug replenished every 3 days, after which cell viability was estimated using CellTitreGlo reagent (Promega) and a Perkin Elmer Victor X4 Multilabel Microplate Reader. Cell survival assays using MCF-10A cells were carried out in the same way, using 500 cells per well in 24-well plates and a drug exposure period of 10 continuous days.

### Colony formation assays

2,000 CAPAN-1 or 1,000 SUM149 cells were seeded per well in 6-well plates (Corning). The following day, cells were exposed to drug or the drug vehicle, DMSO for 14 (CAPAN-1) or 10 continuous days (SUM149) , with media and drug replenished every 3 days, after which colonies were fixed with 10% (v/v) Trichloroacetic acid (TCA) and then stained using sulforhodamine B (SRB). Colonies (particle size ≥ 60 pixels and a circularity of 0.30-1.00) were counted using an ImageJ plate count protocol (http://dx.doi.org/10.17504/protocols.io.f2mbqc6).

### Compilation of the patient reversion cohort and the characterisation of reversion types

The compilation, characterisation and analysis of patient reversions was carried out as described in (*10, 40*). In brief, 848 *BRCA1/2* reversions in either breast, prostate, ovarian or pancreatic cancers from 384 patients with confirmed platinum salt or PARP inhibitor resistance were curated via an analysis of peer reviewed literature (PubMed search, cutoff December 2024, see Supplementary Table S1 in (*40*)). For each reversion mutation, the allele containing both the pathogenic *BRCA1/2* mutation and the corresponding reversion was systematically transcribed at the transcript level to assess whether the coding sequence was restored. Events that did not restore the reading frame were excluded from further analyses. Variants were standardized to HGVS nomenclature using a single reference transcript per gene. The transcript-level consequence of each reversion and its genomic coordinates (hg38) were obtained using Ensembl Variant Effect Predictor (*55*) and ANNOVAR (*56*). The curated and standardised reversion data was made freely accessible at https://software.icr.ac.uk/app/reversions-web.

The classification of each reversion mutation into one of eight reversion types was carried out manually and is described in detail in (*40*). The eight reversion types included: (i) deletions (i.e., intra-exon deletions or secondary frameshift mutations that delete part of the gene); (ii) deletion-insertions; (iii) insertions; (iv) substitutions; (v) true reversion (i.e., restoration of the wild type DNA sequence); (vi) Genomic deletion of exon(s) (inter-exon deletion) or exon skipping; (vii) splice reversion mutations; or (viii) other (i.e., events that are not covered by the other categories). Reversions classified as deletions (class i), were subsequently analysed as shown in Fig. 1C and Fig. 1F according to the extent of nucleotide homology flanking each deletion event.

### CRISPR-induced reversion assay

CAPAN-1 and SUM149 cells were seeded onto 12-well plates at a density of 100,000 cells per well (day -1). The following day (day 0), for four hours prior to sgRNA transfection and for four days after, cells were exposed to the following: (i) drug vehicle (0.1% DMSO); (ii) 0.1 μM olaparib; (iii) 12 μM ART558; (iv) 0.05 μM olaparib plus 6 μM ART558; (v) 0.1 μM ART693; (vi) 0.05 μM olaparib plus 0.05 μM ART693; (vii) 6 μM AZD7648; (viii) 0.05 μM olaparib plus 3 μM AZD7648; (ix) 6 μM ART558 plus 3 μM AZD7648; and (x) 0.05 μM ART693 plus 3 μM AZD7648. Drug concentrations used during CRISPR-Cas9 mutagenesis were chosen such that they did not reduce cell viability over the four days of drug exposure or reduce clonogenic capacity in cells subsequently cultured in DMSO for an additional 14 days (data not shown).

After four hours of drug exposure, a transfection mixture was prepared in Opti-MEM (ThermoFisher Scientific) and then added to drug containing media. The transfection mixture included: (i) 0.5 μg of Edit-R tracrRNA (#U-002005-05, Horizon Discovery); (ii) 0.5 μg of guide crRNA (see below); (iii), 2.5 μg of TrueCut™ Cas9 Protein v2 (ThermoFisher Scientific); (iv) 5 μL Cas9 PLUS™ and 3 μL CRISPRmax Lipofectamine from a Lipofectamine™ CRISPRMAX™ Cas9 Transfection Reagent kit (ThermoFisher Scientific). Guide crRNA used were either the Edit-R non-targeting control (NTC) crRNA (Horizon Discovery #U-007501-01-05), a bespoke designed *BRCA2* targeting crRNA (5’-CAGCAAGGGAAAATCTGTCC-3’, Horizon Discovery) or a bespoke designed *BRCA1* targeting crRNA (5’-TTTTCTTCTCTTGGAAGGCT-3’, Horizon Discovery).

Four days after transfection (day 4), cells were washed in PBS, trypsinised and then counted using a Countess 3 Cell Counter. Cells were then transferred into 6-well plates (1,000/well) or 10 cm dishes (remaining cells). To recover cells with *BRCA1/2* reversion mutations after CRISPR-Cas9 DSB formation, cells were selected by exposing them to a high concentration (5 μM) of the PARP inhibitor olaparib (day 4-17). Drug containing media was refreshed twice per week. At the experimental endpoint (day 17), cells from 10 cm dishes were washed in PBS, trypsinised and then counted using a Countess 3 Cell Counter, after which cell pellets were frozen at –20 °C for later DNA extraction. Colonies in 6 well plates were fixed and counted as described in “Colony formation assays”.

Genomic DNA was extracted from frozen cell pellets using the DNeasy Blood & Tissue Kit (Qiagen) following manufacturer’s instructions. For PCR reactions PCR primers were used that included partial Illumina® adapter sequences (forward 5’-ACACTCTTTCCCTACACGACGCTCTTCCGATCT-3’ or reverse 5’-GACTGGAGTTCAGACGTGTGCTCTTCCGATCT-3’) added to BRCA2 -specific primers: the design of the Forward primer was (Illumina® adapter sequences in lower case): 5’-acactctttccctacacgacgctcttccgatctGCACGCATTCACATAAGGTTTTTGC-3’ and the Reverse primer was (5’-gactggagttcagacgtgtgctcttccgatctACTTGCTTTCCACTTGCTGTACT-3’. Use of these primers generated 457 bp amplicons encompassing the *BRCA2* c.5946delT pathogenic mutation, the premature stop codon caused by the c.5946delT mutation and the CRISPR-cut site in *BRCA2*. For BRCA1 -specific primers: the design of the Forward primer was (Illumina® adapter sequences in lower case): 5’-acactctttccctacacgacgctcttccgatctTTCTAGCAGTGAAGAGATAAAG-3’ and the Reverse primer was (5’-gactggagttcagacgtgtgctcttccgatctTTCCCTAGAGTGCTAACTTC-3’. Use of these primers generated 447 bp amplicons encompassing the *BRCA1* c.2169delT pathogenic mutation, the premature stop codon caused by the c.2169delT mutation and the CRISPR-cut site in *BRCA1*. PCR was performed using the Q5® High-Fidelity 2X Master Mix (New England Biolabs) and DNA gel electrophoresis used to confirm appropriate amplification of PCR products. PCR products were isolated using a Macherey-Nagel™ NucleoSpin™ Gel and PCR Clean-up kit (Macherey-Nagel) following the manufacturer’s instructions. Each DNA sample isolated from PCR was then diluted to a concentration of 20 ng/μL prior to sequencing using Amplicon-EZ next generation sequencing (Azenta Life Sciences).

### SIQPlotteR analysis of Cas9-induced repair outcomes and reversion detection

Sequence Interrogation and Quantification (SIQ (*36, 44*)) was used to filter and align NGS sequence reads to the CAPAN-1 *BRCA2*^mutant^ sequence and the SUM149 *BRCA1*^mutant^ sequence. SIQPlotteR (Version 1.0, https://siq.researchlumc.nl/SIQPlotteR/) was used to generate tornado plots. *BRCA1/2* reversions were identified using The R package REVERT, as previously described (*7*) (https://cran.r-project.org/web/packages/revert/vignettes/Introduction.html). Deletion-mediated reversion events were selected for microhomology analysis if they were > 1 bp in length and located entirely within coding exons. Three criteria were used to exclude potential sequencing error-related artefactual reversions from analysis: (i) if the reversion event was observed in < 6 reads; (ii) if reversions started or ended within the primer binding sites; or (iii) if the reversion of the open reading frame was seemingly caused by multiple mutational events at different sites in *BRCA1/2* (e.g. two separate deletions).

### Statistical analysis

Statistical analyses were performed using GraphPad Prism version 11.0 (GraphPad Software, USA) or in R. Comparisons among multiple groups were performed using one-way or two-way analysis of variance (ANOVA), followed by the appropriate multiple-comparisons test, as specified in the corresponding figure legends. Dose–response curves were fitted by nonlinear regression using a four-parameter logistic model. Data are presented as means ± SD unless otherwise stated. Significance levels are shown in figures.

## Author contributions

Conceptualization: CJL, SP, ANJT

Methodology: MJG, DBK, CJL, SP, ANJT, LM, HX, FS, SD, DZ, RB, SH, GS

Investigation: MJG, DBK, CJL, SP, ANJT, LM, HX, FS, SD, DZ, RB, SH, GS

Funding acquisition: CJL, SP, ANJT Supervision: CJL, SP, ANJT

Writing – original draft: MJG, DBK, CJL, SP, ANJT

Writing – review & editing: all authors

## Data, code, and materials availability

All data and materials used in the analysis are either provided as part of the supplementary material (Data S1) or available upon reasonable request to the corresponding authors (CJL, SJP, ANJT). All sequencing data will be deposited.

---

**Fig. S1.**
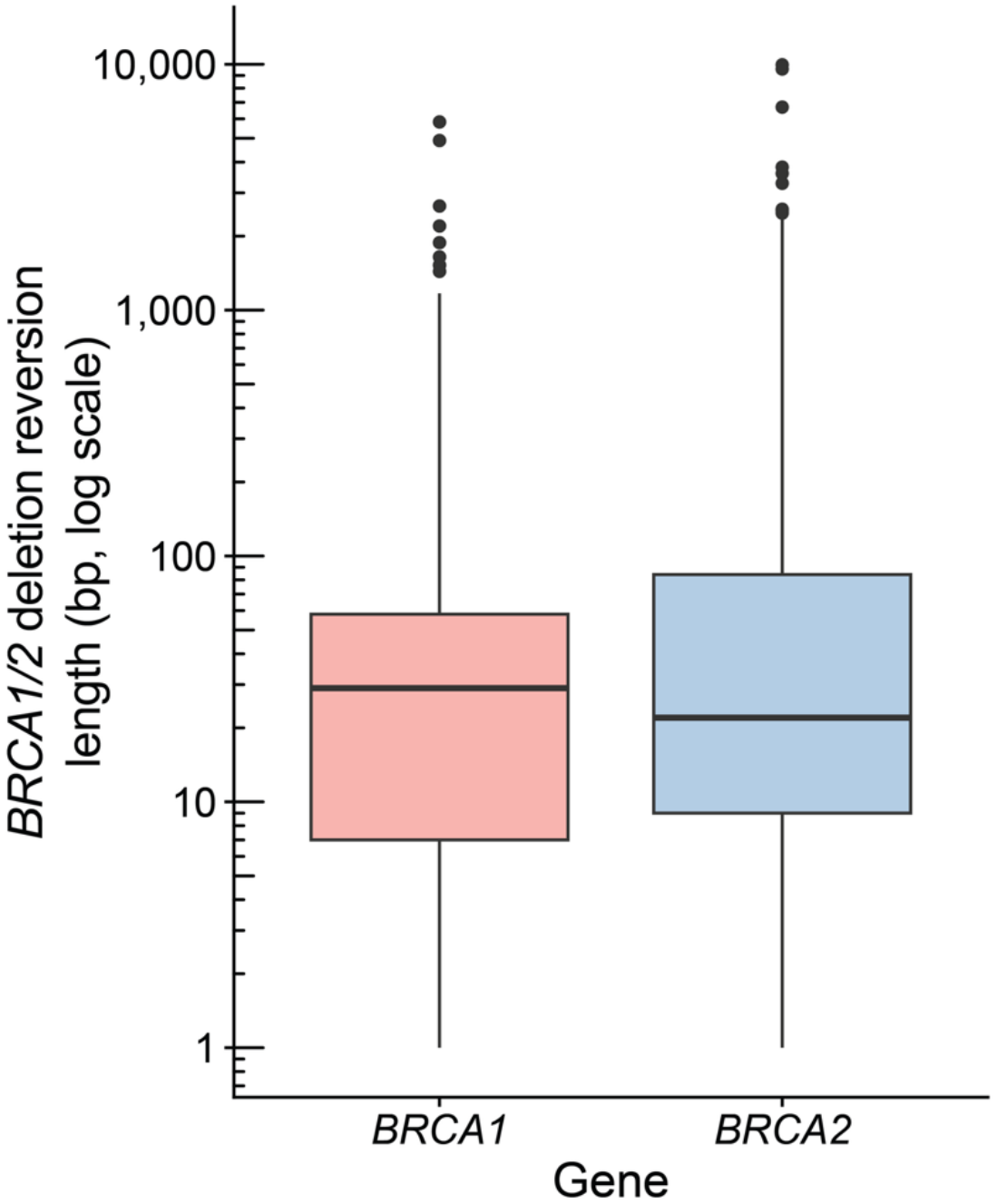
Size of clinical *BRCA1/2* deletion reversion mutations. Box plots illustrating the length (bp) of clinical *BRCA1/2* deletion reversion mutations. For each box, the centre line represents the median, the box boundaries define the 25^th^ and 75^th^ percentiles, and the whiskers define the lower and upper extremes. *p* values were calculated using the Wilcoxon rank sum test.

**Fig. S2.**
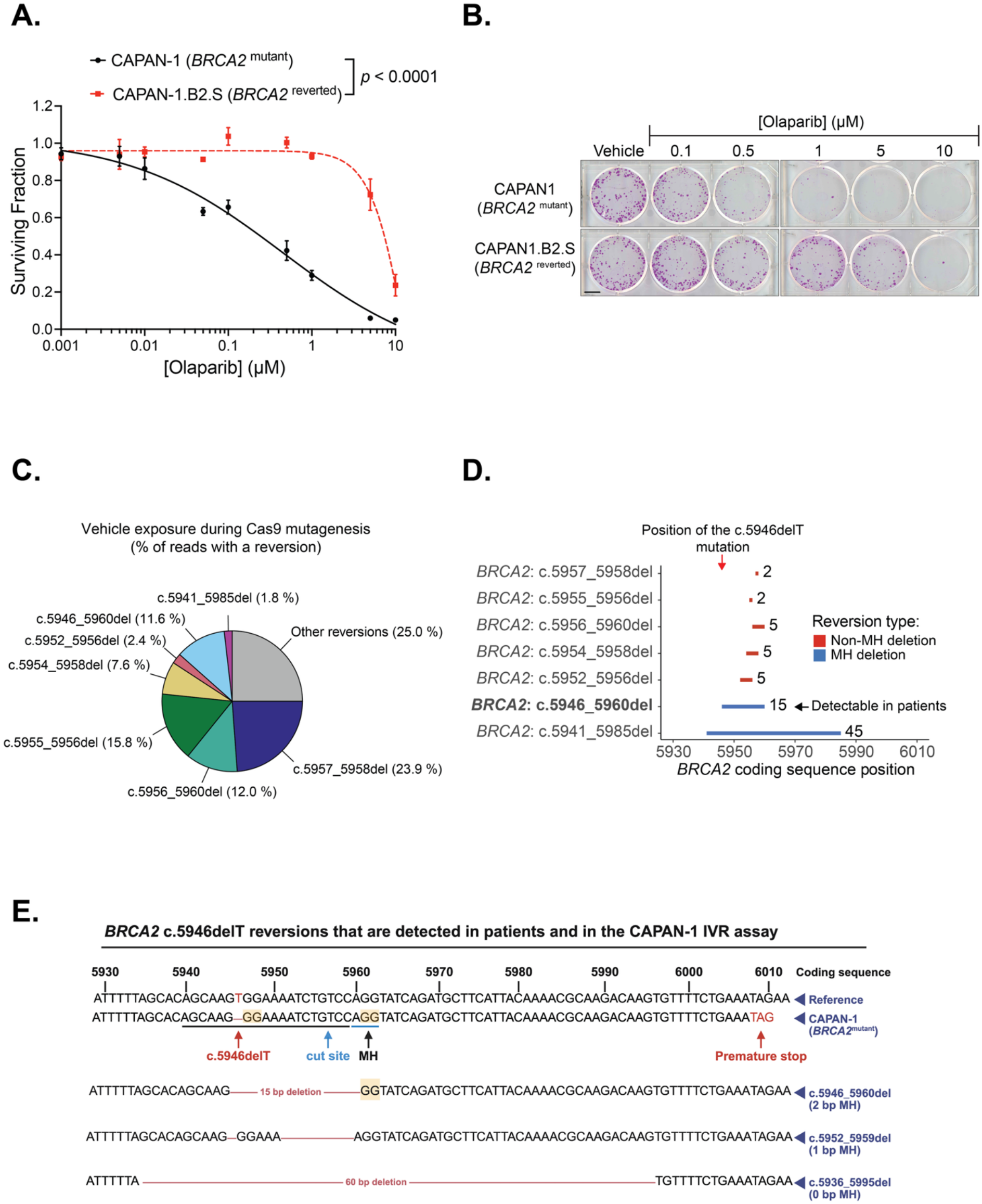
Optimising conditions for the *in vitro* system to assess *BRCA2* reversion mutations. (**A**) 14-day dose-response survival curves (24 well plate assay) for CAPAN-1 (*BRCA2*^mutant^) (black) and CAPAN-1.B2.S (*BRCA2*^reverted^) (red) cells exposed to olaparib. Error bars represent SD from triplicate experiments. *p* value calculated via two-way ANOVA. (**B**) 14-day colony formation assays for CAPAN-1 (*BRCA2*^mutant^) (top) and CAPAN-1.B2.S (*BRCA2*^reverted^) (bottom) exposed to olaparib. Data from both experiments illustrate that 14 days exposure to 5μM olaparib is sufficient to kill the majority of CAPAN-1 (*BRCA2*^mutant^) cells but is a non-lethal concentration in CAPAN-1.B2.S (*BRCA2*^reverted^) cells, indicating 5 μM of olaparib is a suitable concentration to select for cells with reversion mutations. (**C**) Pie chart illustrating that the seven most common CRISPR-induced *BRCA2* reversion mutations detected using the *in vitro* system represent 75 % of all reads with a reversion in CAPAN-1 cells exposed to the drug vehicle DMSO during transfection with a *BRCA2* targeting sgRNA, after 14-days selection with 5 μM olaparib. See Fig. 2C for an overview of the experimental set up. (**D**) The seven most common *BRCA2* reversion mutations detected using the *in vitro* system represented on the *BRCA2* coding sequence. Microhomology associated deletions (≥ 2 bp) and non-microhomology associated deletions (0-1 bp) leading to a reversion are indicated by blue and red lines, respectively. The size of each deletion is listed next to each line. The position of the pathogenic c.5946delT mutation (red arrow) is shown. Reversion mutations include the c.5957_5958del (most common microhomology-independent reversion), c.5955_5956del, c.5956_5960del, c.5946_5960del (most common microhomology-dependent reversion, detected in patients), c.5954_5958del, c.5952_5956del and 5941_5985del mutations. (**E**) Schematic of the *BRCA2* DNA sequence flanking the *BRCA2* c.5946delT mutation and the position of short guide (sgRNA) used to induce *BRCA2* reversions in CAPAN-1 cells. The wild type *BRCA2* nucleotide and amino acid sequence is shown, as well as the nucleotide sequence for three *BRCA2* reversion mutations that emerged in patients with a *BRCA2* c.5946delT mutation and in CAPAN-1 cells using our CRISPR-reversion assay.

**Fig. S3.**
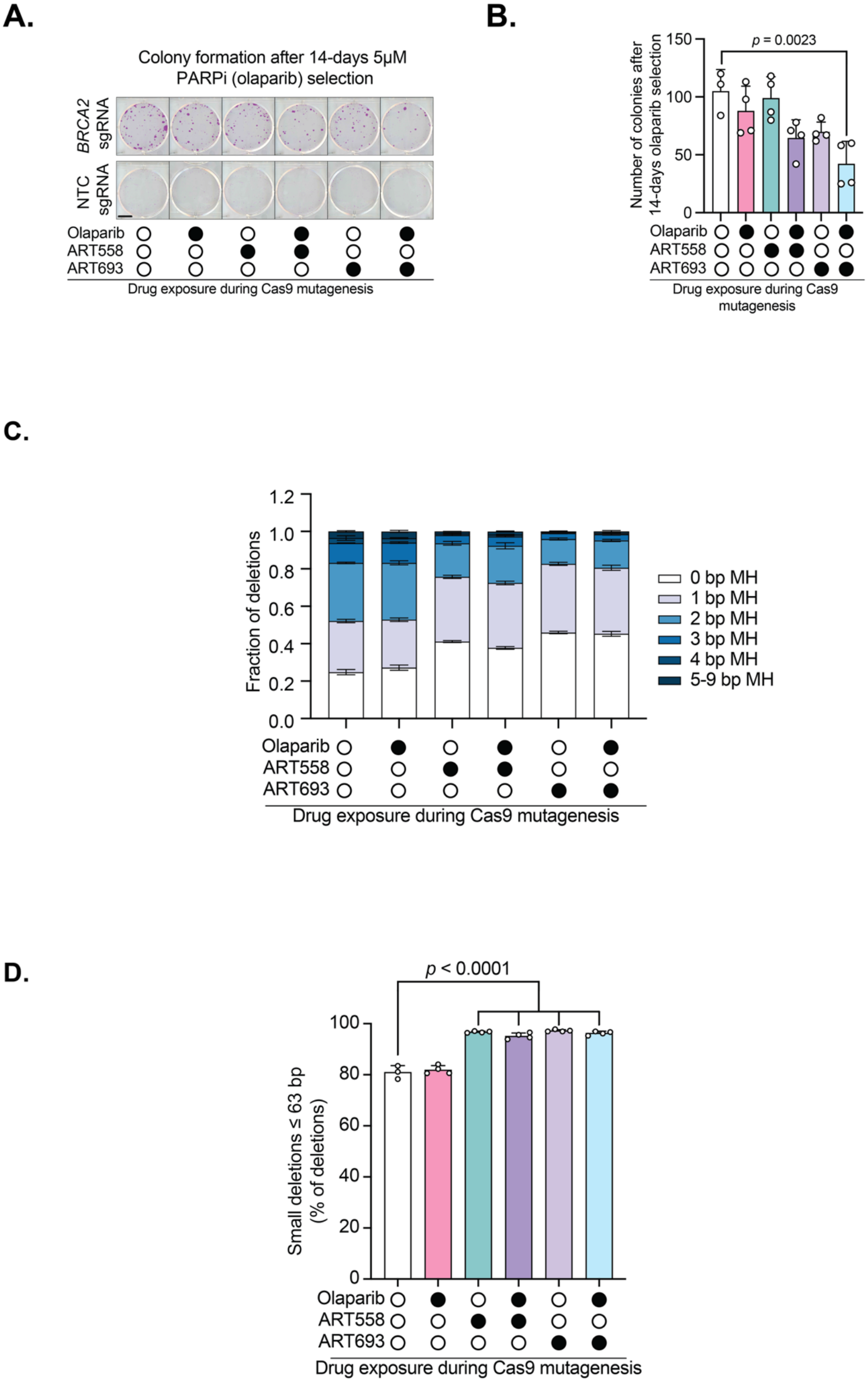
Influence of Polθ inhibition on TMEJ- and NHEJ-dependent repair of DSBs. (**A**) Representative images for the colony formation of CAPAN-1 cells transfected with a non-targeting CRISPR sgRNA (bottom) or a *BRCA2* targeting sgRNA (top). Prior to and during CRISPR-Cas9 mutagenesis cells were exposed to vehicle, olaparib, ART558, ART693, or olaparib in combination with either Polθ inhibitor for four days. After this, cells were subject to 14 days selection with 5 μM olaparib to identify PARPi-resistant colonies. Four technical replicates were included for each condition. scale bar = 1 cm. Images from vehicle and olaparib exposed wells are also used in Fig. 2D, F. (**B**) Bar chart showing the quantification of the colony formation assay. Data demonstrates that combined exposure to olaparib and ART693 during mutagenesis reduces the number of colonies that survive PARPi exposure for reversion selection. Data are the mean ± SD from n = 4 replica experiments (n = 3 for vehicle exposed samples). *p* value calculated via one-way ANOVA multiple comparisons with Tukey’s test. **(C**) Data from tornado plots (Fig. 3B) are summarised in a stacked bar plot and show the distribution of microhomology flanking deletions induced by the *BRCA2* targeting sgRNA. Data illustrates that exposure to ART558 or ART693 reduces the fraction of deletions with ≥ 2 bp of microhomology. Error bars represent SD from n = 4 replica experiments (n = 3 for vehicle exposed samples). (**D**) Bar charts showing NHEJ-dependent DSB repair outcomes such as small deletions (≤ 63 bp) are increased by exposure to ART558 or ART693 prior to reversion selection. Error bars represent SD from n = 4 replica experiments (n = 3 for vehicle exposed samples). *p* value calculated by ANOVA multiple comparisons with Tukey’s test. See Fig. 3A for an overview of the experimental set up.

**Fig. S4.**
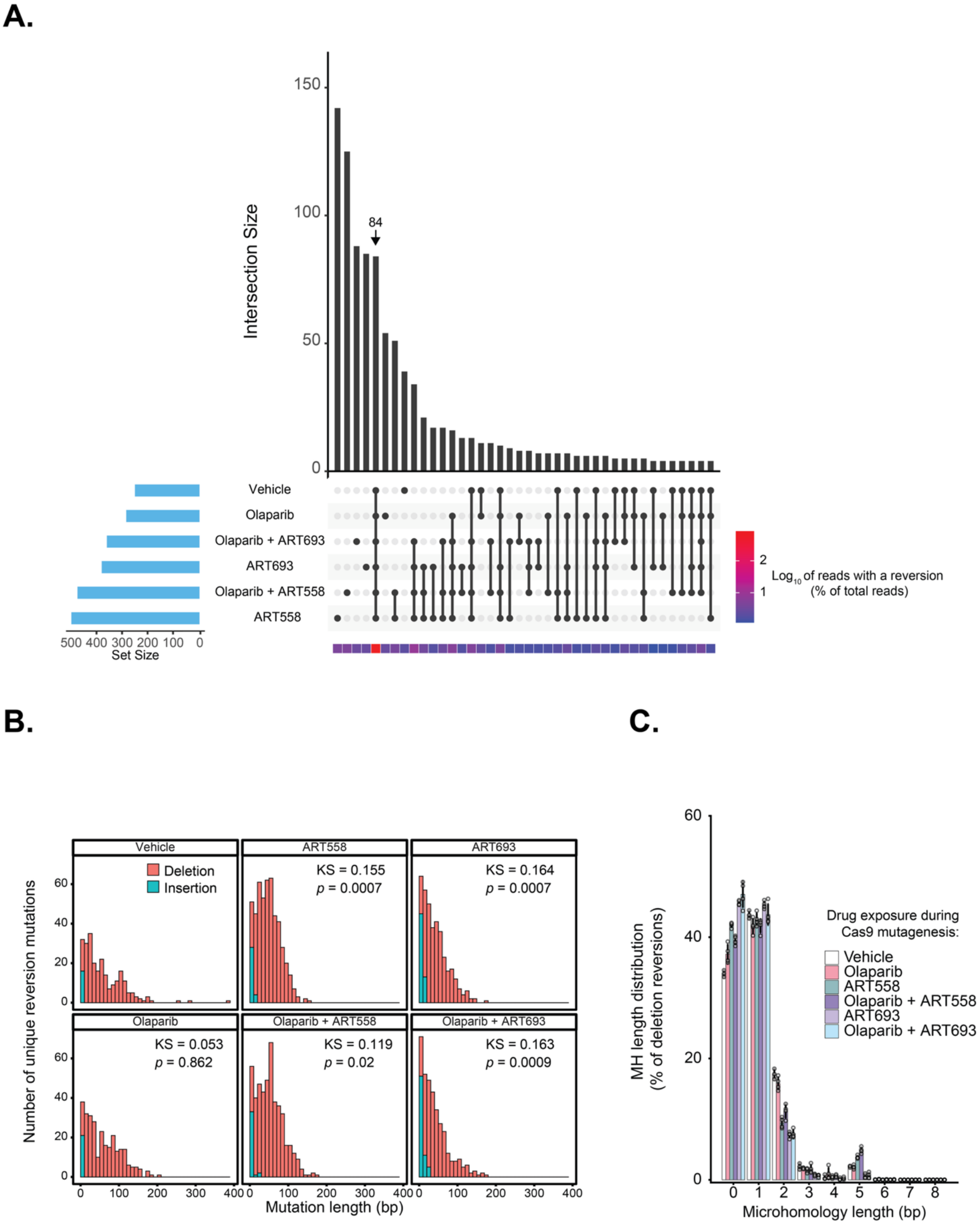
Polθ inhibition increases the diversity of reversion mutations. (**A**) An UpSet plot (*57*) showing 84 shared reversions detected across each condition, and the heatmap below (Log_10_ of the relative frequency of reversions in each intersection) shows these events contributed to the majority of sequencing reads with a reversion. A large number of unique reversions were detectable in samples exposed to the Polθ inhibitors ART558 or ART693 (± olaparib) prior to and during CRISPR-Cas9 mutagenesis, demonstrating that when Polθ is inhibited, processes that generate a more diverse mutagenic spectrum compensate for Polθ and generate reversions. However, the heatmap below (Log_10_ of the relative frequency of reversions in each intersection) highlights these reversions make a smaller contribution to the overall reversion frequency than those detected across each condition. (**B**) Histograms showing the distribution of mutation lengths for unique reversion mutations for each drug exposure. Deletions are shown in red and insertions are shown in blue. Bar heights represent the number of unique reversion events per mutation size bin. Empirical distributions for each drug exposure were compared with samples that were exposed to the drug vehicle DMSO during mutagenesis, using a two-sample Kolmogorov–Smirnov (KS) test, with the KS statistic and corresponding *p* value indicated in each panel. Data from histograms demonstrate that exposure to either Polθ inhibitor (± olaparib) during mutagenesis increases the diversity of reversion mutations. (**C**) Bar chart showing the distribution of microhomology lengths flanking CRISPR-induced *BRCA2* reversion events occurring via deletions. The majority of reversions are flanked by 0-1 bp of microhomology. Exposure to either Polθ inhibitor during mutagenesis increases the percentage of reversion mutations flanked by 0 bp of microhomology. Exposure to ART558, but not ART693, during mutagenesis does increase the percentage of reversions with 5 bp of microhomology. This is due to an increase in the *BRCA2* c.5941_5985del reversion mutation. Excluding this event exposure to either Polθ inhibitor decreases the percentage of reversion mutations with ≥ 2 bp of microhomology. Error bars represent SD from n = 4 replica experiments (n = 3 for vehicle exposed samples). See Fig. 3A for an overview of the experimental set up.

**Fig. S5.**
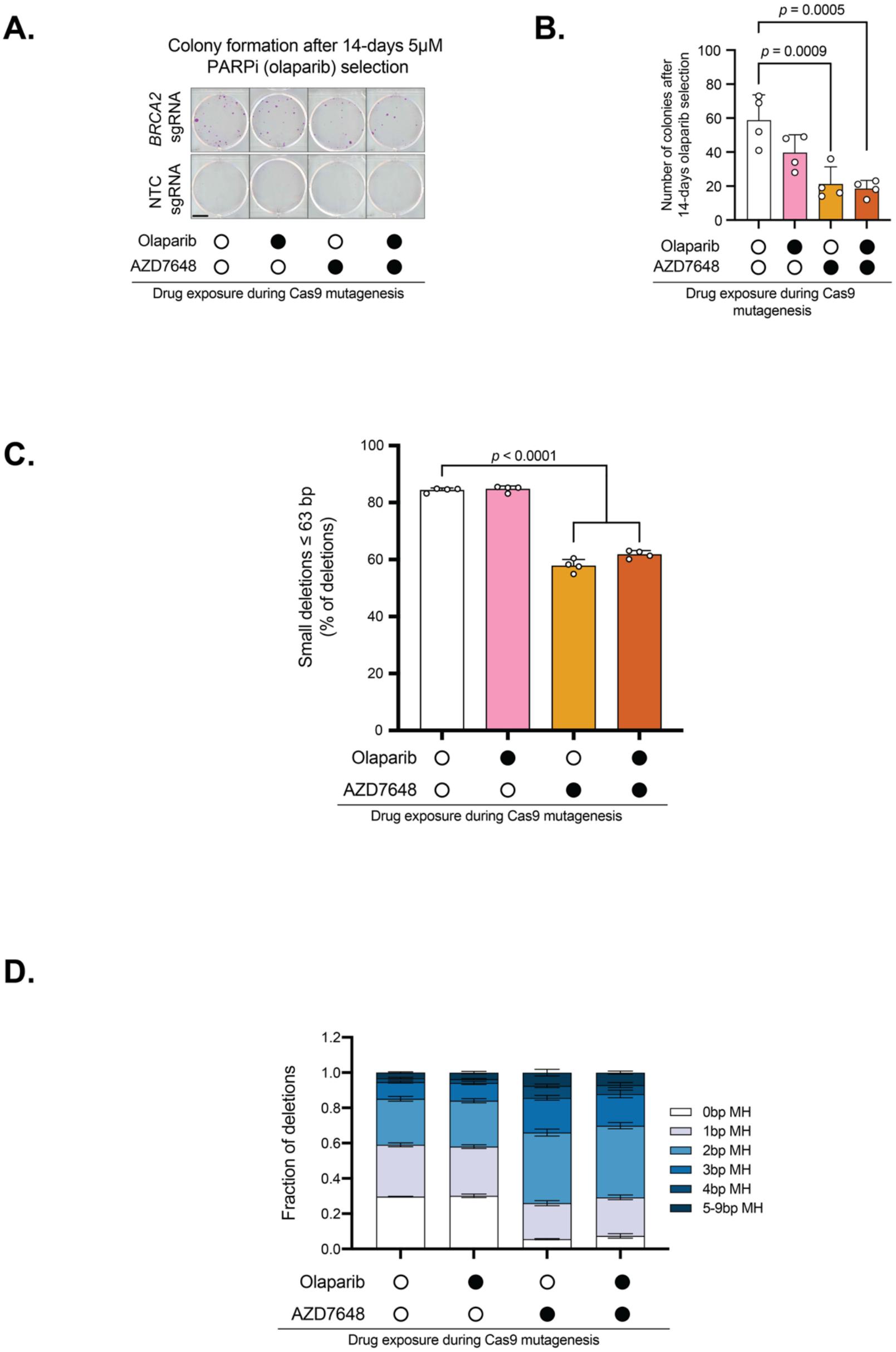
Influence of DNAPK inhibition on TMEJ- and NHEJ-dependent repair of DSBs. (**A**) Representative images for the colony formation of CAPAN-1 cells transfected with a non-targeting CRISPR sgRNA (bottom) or a *BRCA2* targeting sgRNA (top). Prior to and during CRISPR-Cas9 mutagenesis cells were exposed to vehicle, olaparib, AZD7648 or olaparib in combination with AZD7648 for 4 days. After this, cells were subject to 14 days selection with 5 μM olaparib to identify PARPi-resistant colonies. Four technical replicates were included for each condition. Scale bar = 1 cm. (**B**) Bar chart showing the quantification of the colony formation assay. Exposure to AZD7648 prior to reversion selection can significantly reduce the number of colonies that survive PARPi exposure for reversion selection. Error bars represent SD from n = 4 replica experiments. *p* value calculated by ANOVA multiple comparisons with Tukey’s test. (**C**) Bar chart showing NHEJ-dependent DSB repair outcomes (i.e., including those that do not necessarily lead to a function-restoring reversion) such as small deletions (≤ 63 bp) are significantly decreased by exposure to AZD7648 during mutagenesis. Error bars represent SD from n = 4 replica experiments. *p* value calculated by ANOVA multiple comparisons with Tukey’s test. (**D**) Data from tornado plots (Fig. 4B) are summarised in a stacked bar plot and show the distribution of microhomology flanking deletions induced by the *BRCA2* targeting sgRNA. Data illustrates that exposure to AZD7648 increases the fraction of deletions with ≥ 2 bp of microhomology. Error bars represent SD from n = 4 replica experiments. See Fig. 4A for an overview of the experimental set up.

**Fig. S6.**
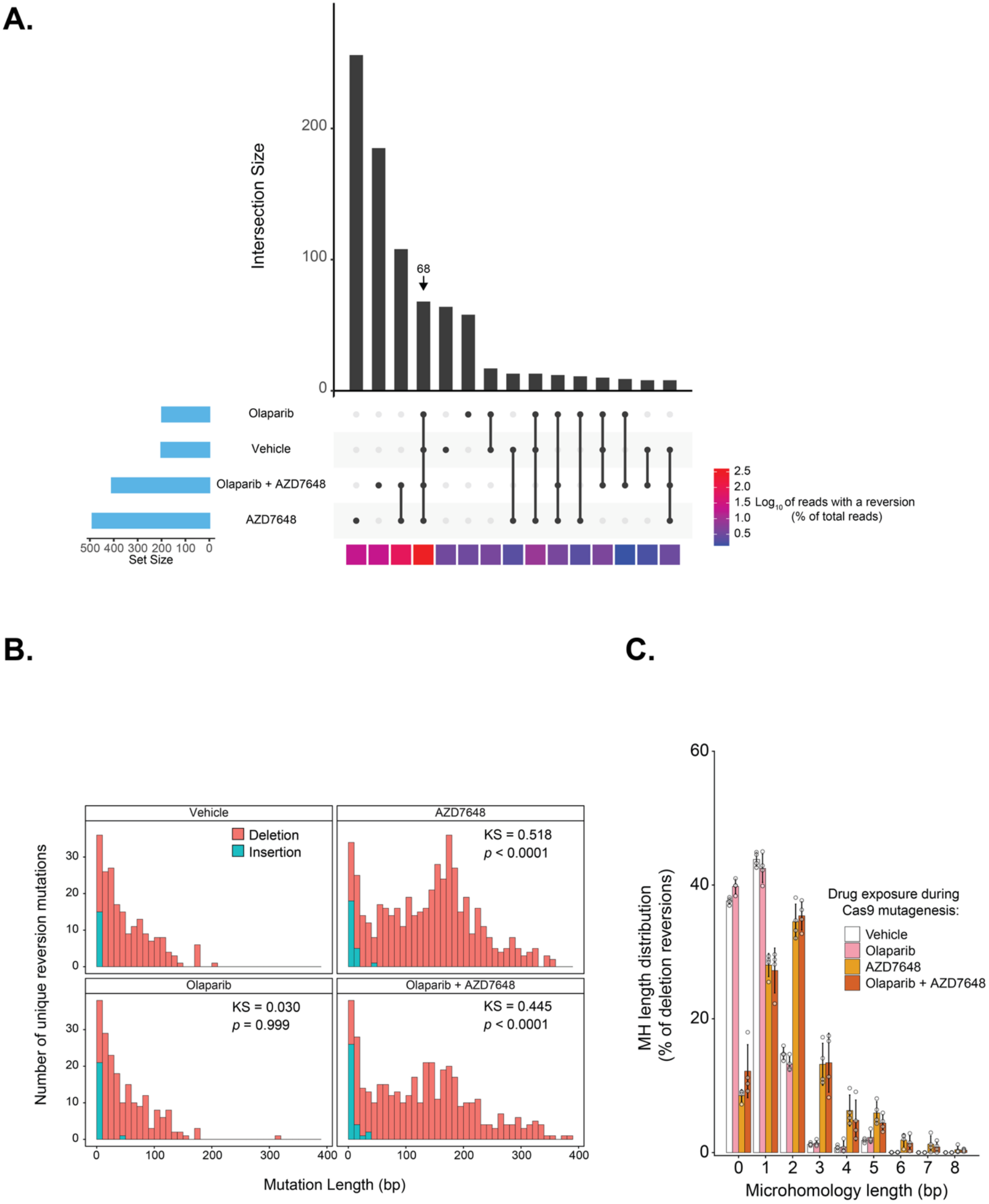
DNAPK inhibition increases the diversity of reversion mutations. (**A**) An UpSet plot (*57*) showing 68 shared reversions are detected across each condition, and the heatmap below (Log_10_ of the relative frequency of reversions in each intersection) shows these events contributed to the majority of sequencing reads with a reversion. A large number of unique reversions were detectable in samples exposed to the DNAPK inhibitor AZD7648 (± olaparib) prior to and during CRISPR-Cas9 mutagenesis, demonstrating that when NHEJ is suppressed, processes that generate a more diverse mutagenic spectrum compensate for DNAPK inhibitor and generate reversions. The heatmap below (Log_10_ of the relative frequency of reversions in each intersection) highlights that reversions that emerge following exposure to AZD7648 (± olaparib) during mutagenesis make a large contribution to the overall reversion frequency, suggesting these are abundant reversion events that emerge to compensate for DNAPK inhibition. (**B**) Histograms showing the distribution of mutation lengths for unique reversion mutations for each drug exposure. Deletions are shown in red and insertions are shown in blue. Bar heights represent the number of unique reversion events per mutation size bin. Empirical distributions for each drug exposure were compared with samples that were exposed to the drug vehicle DMSO during mutagenesis, using a two-sample Kolmogorov–Smirnov (KS) test, with the KS statistic and corresponding *p* value indicated in each panel. Data from histograms demonstrate that exposure to the DNAPK inhibitor AZD7648 (± olaparib) during mutagenesis increases the diversity of reversion mutations. (**C**) Bar chart showing the distribution of microhomology lengths flanking CRISPR-induced *BRCA2* reversion events occurring via deletions. The majority of reversions were flanked by 0-1 bp of microhomology but a decrease in these events and proportional increase in events with 2-8 bp of microhomology can be observed in samples exposed to AZD7648 during mutagenesis. Error bars represent SD from n = 4 replica experiments. See Fig. 4A for an overview of the experimental set up.

**Fig. S7.**
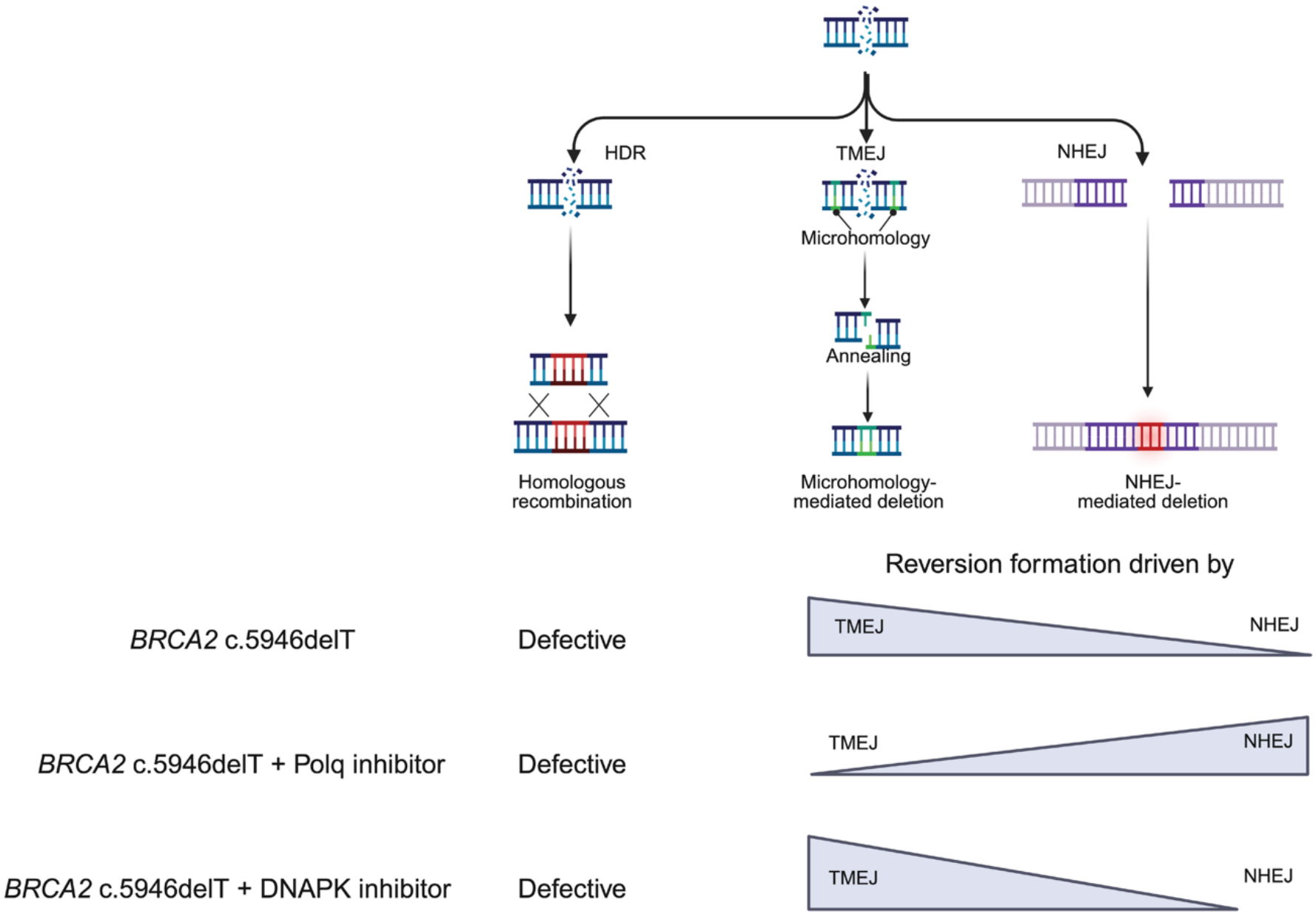
A reciprocal relationship between the major double strand break repair pathways in *BRCA2* reversion formation. Schematic depicting the impact of Polθ and DNAPK inhibition on *BRCA2* reversion formation when assessed using our *in vitro* system in CAPAN-1 (*BRCA2*^mutant^) cells.

**Fig. S8.**
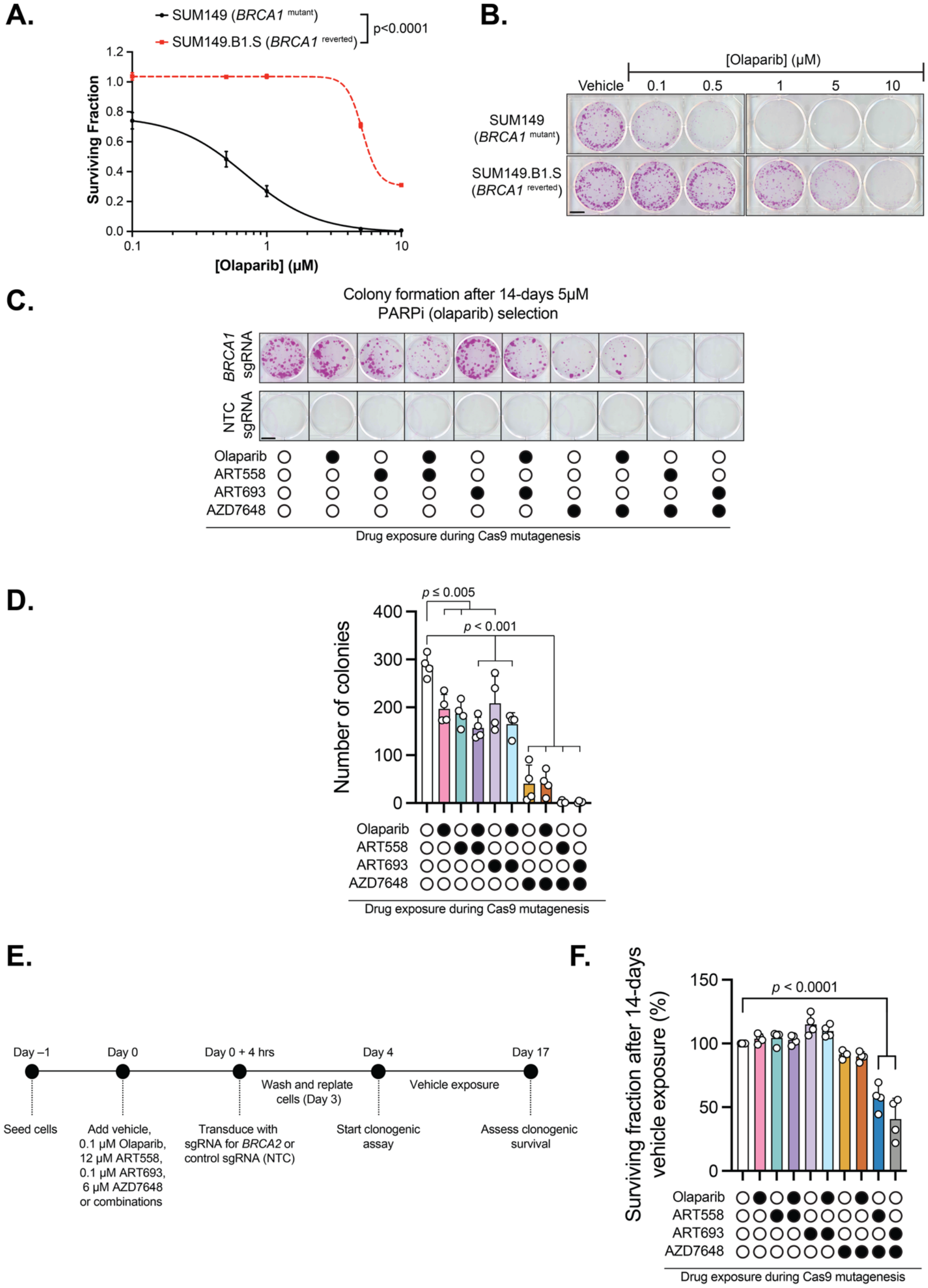
*In vitro* system to assess *BRCA1* reversion mutations in SUM149 cells. (**A**) 10-day dose-response survival curves (CTG assay) for SUM149 (*BRCA1*^mutant^) (black) and SUM149.B1.S (*BRCA1*^reverted^) (red) cells exposed to olaparib. Error bars represent SD from triplicate experiments. *p* value calculated via two-way ANOVA. **(B)** 10-day colony formation assays for SUM149 (*BRCA1*^mutant^) (top) and SUM149.B1.S (*BRCA1*^reverted^) (bottom) exposed to olaparib. Data from both experiments illustrate that 10 days exposure to 5μM olaparib is sufficient to kill the majority of SUM149 (*BRCA1*^mutant^) cells but is a non-lethal concentration in SUM149.B1.S (*BRCA1*^reverted^) cells, indicating 5 μM of olaparib is a suitable concentration to select for cells with reversion mutations. **(C)** Representative images for the colony formation of SUM149 cells transfected with a non-targeting CRISPR sgRNA (bottom) or a *BRCA1* targeting sgRNA (top). Prior to and during CRISPR-Cas9 mutagenesis cells were exposed to vehicle, olaparib, ART558, ART693, AZD7648 or inhibitor combinations for four days. After this, cells were subject to 14 days selection with 5 μM olaparib to identify PARPi-resistant colonies. Four technical replicates were included for each condition. scale bar = 1 cm. **(D)** Bar chart showing the quantification of the colony formation assay. Data demonstrates that exposure to DNAPKi (± PARPi) or combined exposure to DNAPKi and Polθi during mutagenesis reduces the number of colonies that survive PARPi exposure for reversion selection. Data are the mean ± SD from n = 4 replica experiments. *p* value calculated via one-way ANOVA multiple comparisons with Tukey’s test. **(E)** Schematic representation of the assessment of clonogenic survival in SUM149 (*BRCA1*^mutant^) cells after drug exposure, CRISPR-Cas9 mutagenesis and 14-days growth in the drug vehicle, DMSO. **(F)** Bar chart showing the quantification of the colony formation assay of SUM149 (*BRCA1*^mutant^) cells transfected with a *BRCA1* targeting sgRNA. Prior to and during CRISPR-Cas9 mutagenesis cells were exposed to vehicle, olaparib, ART558, ART693, AZD7648 or inhibitor combinations. Cells were then cultured for 14 days in the drug vehicle, DMSO, before clonogenic survival was assessed. Data demonstrates that combined inhibition of Polθ and DNAPK reduces colony formation after 14-days growth in the drug vehicle, DMSO. Error bars represent SD from n = 4 replica experiments. *p* value calculated by ANOVA multiple comparisons with Tukey’s test.

**Fig. S9.**
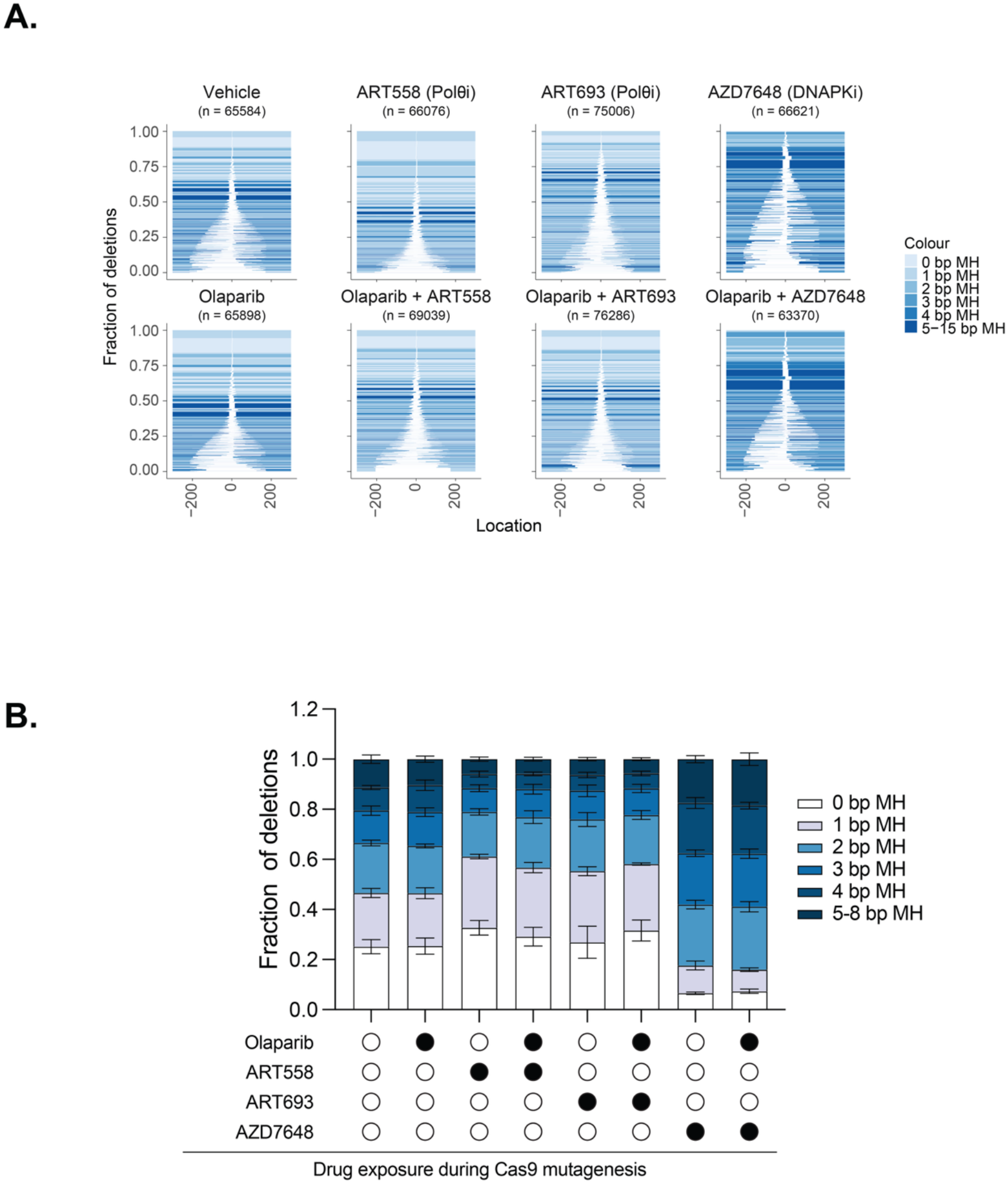
Influence of Polθ or DNAPK inhibition on TMEJ- and NHEJ-dependent repair of DSBs. (**A**) Tornado plots (*35*) illustrating all deletion events (i.e., including reversions as well as deletions that do not revert *BRCA1*) in cells exposed to indicated drugs during mutagenesis and subsequently selected in olaparib. The height of each coloured bar represents the contribution to the total fraction of deletions (*y* axis). The degree of colouring reflects the extent of microhomology used for deletion formation (see key). Data are plotted relative to the *BRCA1* targeting sgRNA break site (location 0 on the *X* axis) and sorted by deletion size. Data shown are a representative image from one replica in each condition. **(B)** Data from tornado plots are summarised in a stacked bar plot and show the distribution of microhomology flanking deletions induced by the *BRCA1* targeting sgRNA. Data illustrates that exposure to ART558 or ART693 reduces the fraction of deletions with 3 to 8 bp of microhomology. The data also demonstrates that exposure to the DNAPK inhibitor increases the proportion of deletions with ≥ 2 bp of microhomology. Error bars represent SD from n = 4 replica experiments (n = 3 for ART693 exposed samples). See Fig. 6B for an overview of the experimental set up.

**Fig. S10.**
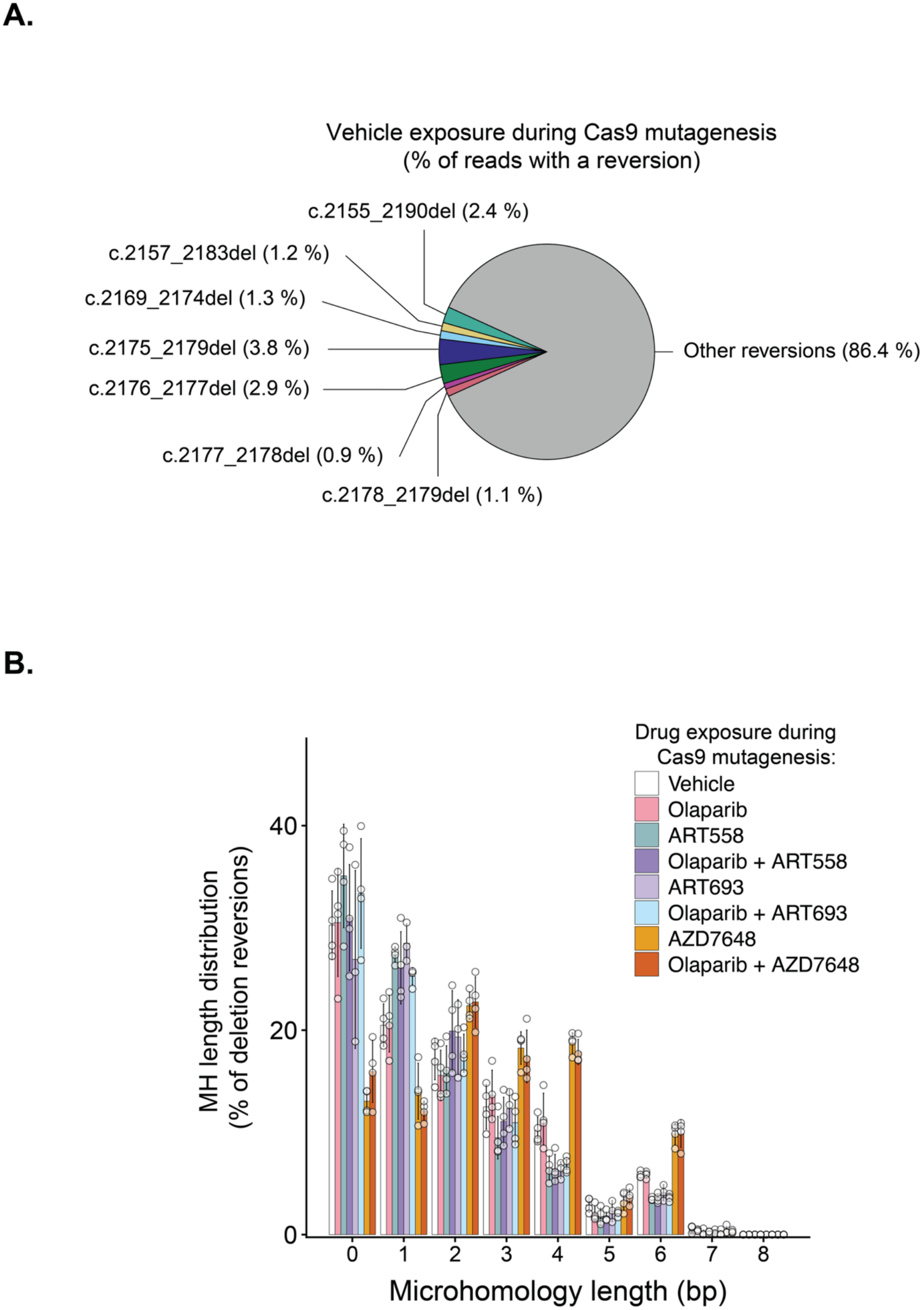
Polθ and DNAPK inhibition increases the diversity of reversion mutations. **(A)** Pie chart illustrating that the seven most common CRISPR-induced *BRCA1* reversion mutations detected using the *in vitro* system represent 13.6 % of all reads with a reversion in SUM149 cells exposed to the drug vehicle DMSO during transfection with a *BRCA1* targeting sgRNA, after 14-days selection with 5 μM olaparib. **(B)** Bar chart showing the distribution of microhomology lengths flanking CRISPR-induced *BRCA1* reversion events occurring via deletions. The majority of reversions were flanked by 0-1 bp of microhomology but a decrease in these events and proportional increase in events with 2-8 bp of microhomology can be observed in samples exposed to AZD7648 during mutagenesis. The data also show exposure to either Polθ inhibitor during mutagenesis increases the percentage of reversion mutations flanked by 1 bp of microhomology and decreases the percentage of reversion mutations with 3-8 bp of microhomology. Error bars represent SD from n = 4 replica experiments (n = 3 for ART693 exposed samples). See Fig. 6B for an overview of the experimental set up.

## Data S1. Source data

Source data for figures and supplementary figures used in this manuscript.

## REFERENCES

1. H. Farmer, N. McCabe, C. J. Lord, A. N. Tutt, D. A. Johnson, T. B. Richardson, M. Santarosa, K. J. Dillon, I. Hickson, C. Knights, N. M. Martin, S. P. Jackson, G. C. Smith, A. Ashworth, Targeting the DNA repair defect in BRCA mutant cells as a therapeutic strategy. Nature 434, 917–921 (2005).

2. H. E. Bryant, N. Schultz, H. D. Thomas, K. M. Parker, D. Flower, E. Lopez, S. Kyle, M. Meuth, N. J. Curtin, T. Helleday, Specific killing of BRCA2-deficient tumours with inhibitors of poly(ADP-ribose) polymerase. Nature 434, 913–917 (2005).

3. C. J. Lord, A. Ashworth, PARP inhibitors: Synthetic lethality in the clinic. Science 355, 1152–1158 (2017).

4. M. P. Dias, S. C. Moser, S. Ganesan, J. Jonkers, Understanding and overcoming resistance to PARP inhibitors in cancer therapy. Nat Rev Clin Oncol 18, 773–791 (2021).

5. L. J. Barber, S. Sandhu, L. Chen, J. Campbell, I. Kozarewa, K. Fenwick, I. Assiotis, D. N. Rodrigues, J. S. Reis Filho, V. Moreno, J. Mateo, L. R. Molife, J. De Bono, S. Kaye, C. J. Lord, A. Ashworth, Secondary mutations in BRCA2 associated with clinical resistance to a PARP inhibitor. J Pathol 229, 422–429 (2013).

6. G. Seed, N. Beije, W. Yuan, C. Bertan, J. Goodall, A. Lundberg, M. Tyler, I. Figueiredo, R. Pereira, C. Baker, D. Bogdan, L. Gallagher, J. P. Cieslik, S. Greening, M. Lambros, R. Neves, L. Magraner-Pardo, G. Fowler, B. Ebbs, S. Miranda, P. Flohr, D. Bianchini, P. Rescigno, N. Porta, E. Hall, B. Gurel, N. Tunariu, A. Sharp, S. Pettit, N. H. Stoecklein, S. Sandhu, D. Quigley, C. J. Lord, J. Mateo, S. Carreira, J. de Bono, Elucidating acquired PARP inhibitor resistance in advanced prostate cancer. Cancer Cell 42, 2113–2123 e2114 (2024).

7. E. Harvey-Jones, M. Raghunandan, L. Robbez-Masson, L. Magraner-Pardo, T. Alaguthurai, A. Yablonovitch, J. Yen, H. Xiao, R. Brough, J. Frankum, F. Song, J. Yeung, T. Savy, A. Gulati, J. Alexander, H. Kemp, C. Starling, A. Konde, R. Marlow, M. Cheang, P. Proszek, M. Hubank, M. Cai, J. Trendell, R. Lu, R. Liccardo, N. Ravindran, A. Llop-Guevara, O. Rodriguez, J. Balmana, N. Lukashchuk, M. Dorschner, L. Drusbosky, I. Roxanis, V. Serra, S. Haider, S. J. Pettitt, C. J. Lord, A. N. J. Tutt, Longitudinal profiling identifies co-occurring BRCA1/2 reversions, TP53BP1, RIF1 and PAXIP1 mutations in PARP inhibitor-resistant advanced breast cancer. Ann Oncol 35, 364–380 (2024).

8. S. M. Noordermeer, H. van Attikum, PARP Inhibitor Resistance: A Tug-of-War in BRCA-Mutated Cells. Trends Cell Biol 29, 820–834 (2019).

9. S. J. Pettitt, C. J. Lord, Dissecting PARP inhibitor resistance with functional genomics. Curr Opin Genet Dev 54, 55–63 (2019).

10. S. J. Pettitt, J. R. Frankum, M. Punta, S. Lise, J. Alexander, Y. Chen, T. A. Yap, S. Haider, A. N. J. Tutt, C. J. Lord, Clinical BRCA1/2 Reversion Analysis Identifies Hotspot Mutations and Predicted Neoantigens Associated with Therapy Resistance. Cancer Discov 10, 1475–1488 (2020).

11. S. L. Edwards, R. Brough, C. J. Lord, R. Natrajan, R. Vatcheva, D. A. Levine, J. Boyd, J. S. Reis-Filho, A. Ashworth, Resistance to therapy caused by intragenic deletion in BRCA2. Nature 451, 1111–1115 (2008).

12. W. Sakai, E. M. Swisher, B. Y. Karlan, M. K. Agarwal, J. Higgins, C. Friedman, E. Villegas, C. Jacquemont, D. J. Farrugia, F. J. Couch, N. Urban, T. Taniguchi, Secondary mutations as a mechanism of cisplatin resistance in BRCA2-mutated cancers. Nature 451, 1116–1120 (2008).

13. K. K. Lin, M. I. Harrell, A. M. Oza, A. Oaknin, I. Ray-Coquard, A. V. Tinker, E. Helman, M. R. Radke, C. Say, L. T. Vo, E. Mann, J. D. Isaacson, L. Maloney, D. M. O’Malley, S. K. Chambers, S. H. Kaufmann, C. L. Scott, G. E. Konecny, R. L. Coleman, J. X. Sun, H. Giordano, J. D. Brenton, T. C. Harding, I. A. McNeish, E. M. Swisher, BRCA Reversion Mutations in Circulating Tumor DNA Predict Primary and Acquired Resistance to the PARP Inhibitor Rucaparib in High-Grade Ovarian Carcinoma. Cancer Discov 9, 210–219 (2019).

14. D. Quigley, J. J. Alumkal, A. W. Wyatt, V. Kothari, A. Foye, P. Lloyd, R. Aggarwal, W. Kim, E. Lu, J. Schwartzman, K. Beja, M. Annala, R. Das, M. Diolaiti, C. Pritchard, G. Thomas, S. Tomlins, K. Knudsen, C. J. Lord, C. Ryan, J. Youngren, T. M. Beer, A. Ashworth, E. J. Small, F. Y. Feng, Analysis of Circulating Cell-Free DNA Identifies Multiclonal Heterogeneity of BRCA2 Reversion Mutations Associated with Resistance to PARP Inhibitors. Cancer Discov 7, 999–1005 (2017).

15. J. Goodall, J. Mateo, W. Yuan, H. Mossop, N. Porta, S. Miranda, R. Perez-Lopez, D. Dolling, D. R. Robinson, S. Sandhu, G. Fowler, B. Ebbs, P. Flohr, G. Seed, D. N. Rodrigues, G. Boysen, C. Bertan, M. Atkin, M. Clarke, M. Crespo, I. Figueiredo, R. Riisnaes, S. Sumanasuriya, P. Rescigno, Z. Zafeiriou, A. Sharp, N. Tunariu, D. Bianchini, A. Gillman, C. J. Lord, E. Hall, A. M. Chinnaiyan, S. Carreira, J. S. de Bono, T.-A. investigators, Circulating Cell-Free DNA to Guide Prostate Cancer Treatment with PARP Inhibition. Cancer Discov 7, 1006–1017 (2017).

16. O. Kondrashova, M. Nguyen, K. Shield-Artin, A. V. Tinker, N. N. H. Teng, M. I. Harrell, M. J. Kuiper, G. Y. Ho, H. Barker, M. Jasin, R. Prakash, E. M. Kass, M. R. Sullivan, G. J. Brunette, K. A. Bernstein, R. L. Coleman, A. Floquet, M. Friedlander, G. Kichenadasse, D. M. O’Malley, A. Oza, J. Sun, L. Robillard, L. Maloney, D. Bowtell, H. Giordano, M. J. Wakefield, S. H. Kaufmann, A. D. Simmons, T. C. Harding, M. Raponi, I. A. McNeish, E. M. Swisher, K. K. Lin, C. L. Scott, A. S. Group, Secondary Somatic Mutations Restoring RAD51C and RAD51D Associated with Acquired Resistance to the PARP Inhibitor Rucaparib in High-Grade Ovarian Carcinoma. Cancer Discov 7, 984–998 (2017).

17. L. Tobalina, J. Armenia, E. Irving, M. J. O’Connor, J. V. Forment, A meta-analysis of reversion mutations in BRCA genes identifies signatures of DNA end-joining repair mechanisms driving therapy resistance. Ann Oncol 32, 103–112 (2021).

18. A. Sfeir, M. Tijsterman, M. McVey, Microhomology-Mediated End-Joining Chronicles: Tracing the Evolutionary Footprints of Genome Protection. Annu Rev Cell Dev Biol 40, 195–218 (2024).

19. S. Nik-Zainal, H. Davies, J. Staaf, M. Ramakrishna, D. Glodzik, X. Zou, I. Martincorena, L. B. Alexandrov, S. Martin, D. C. Wedge, P. Van Loo, Y. S. Ju, M. Smid, A. B. Brinkman, S. Morganella, M. R. Aure, O. C. Lingjaerde, A. Langerod, M. Ringner, S. M. Ahn, S. Boyault, J. E. Brock, A. Broeks, A. Butler, C. Desmedt, L. Dirix, S. Dronov, A. Fatima, J. A. Foekens, M. Gerstung, G. K. Hooijer, S. J. Jang, D. R. Jones, H. Y. Kim, T. A. King, S. Krishnamurthy, H. J. Lee, J. Y. Lee, Y. Li, S. McLaren, A. Menzies, V. Mustonen, S. O’Meara, I. Pauporte, X. Pivot, C. A. Purdie, K. Raine, K. Ramakrishnan, F. G. Rodriguez-Gonzalez, G. Romieu, A. M. Sieuwerts, P. T. Simpson, R. Shepherd, L. Stebbings, O. A. Stefansson, J. Teague, S. Tommasi, I. Treilleux, G. G. Van den Eynden, P. Vermeulen, A. Vincent-Salomon, L. Yates, C. Caldas, L. van’t Veer, A. Tutt, S. Knappskog, B. K. Tan, J. Jonkers, A. Borg, N. T. Ueno, C. Sotiriou, A. Viari, P. A. Futreal, P. J. Campbell, P. N. Span, S. Van Laere, S. R. Lakhani, J. E. Eyfjord, A. M. Thompson, E. Birney, H. G. Stunnenberg, M. J. van de Vijver, J. W. Martens, A. L. Borresen-Dale, A. L. Richardson, G. Kong, G. Thomas, M. R. Stratton, Landscape of somatic mutations in 560 breast cancer whole-genome sequences. Nature 534, 47–54 (2016).

20. R. Ceccaldi, J. C. Liu, R. Amunugama, I. Hajdu, B. Primack, M. I. Petalcorin, K. W. O’Connor, P. A. Konstantinopoulos, S. J. Elledge, S. J. Boulton, T. Yusufzai, A. D. D’Andrea, Homologous-recombination-deficient tumours are dependent on Poltheta-mediated repair. Nature 518, 258–262 (2015).

21. P. A. Mateos-Gomez, F. Gong, N. Nair, K. M. Miller, E. Lazzerini-Denchi, A. Sfeir, Mammalian polymerase theta promotes alternative NHEJ and suppresses recombination. Nature 518, 254–257 (2015).

22. A. Sfeir, L. S. Symington, Microhomology-Mediated End Joining: A Back-up Survival Mechanism or Dedicated Pathway? Trends Biochem Sci 40, 701–714 (2015).

23. S. Haider, R. Brough, S. Madera, J. Iacovacci, A. Gulati, A. Wicks, J. Alexander, S. J. Pettitt, A. N. J. Tutt, C. J. Lord, The transcriptomic architecture of common cancers reflects synthetic lethal interactions. Nat Genet 57, 522–529 (2025).

24. O. Belan, M. Sebald, M. Adamowicz, R. Anand, A. Vancevska, J. Neves, V. Grinkevich, G. Hewitt, S. Segura-Bayona, R. Bellelli, H. M. R. Robinson, G. S. Higgins, G. C. M. Smith, S. C. West, D. S. Rueda, S. J. Boulton, POLQ seals post-replicative ssDNA gaps to maintain genome stability in BRCA-deficient cancer cells. Mol Cell 82, 4664–4680 e4669 (2022).

25. D. Zatreanu, H. M. R. Robinson, O. Alkhatib, M. Boursier, H. Finch, L. Geo, D. Grande, V. Grinkevich, R. A. Heald, S. Langdon, J. Majithiya, C. McWhirter, N. M. B. Martin, S. Moore, J. Neves, E. Rajendra, M. Ranzani, T. Schaedler, M. Stockley, K. Wiggins, R. Brough, S. Sridhar, A. Gulati, N. Shao, L. M. Badder, D. Novo, E. G. Knight, R. Marlow, S. Haider, E. Callen, G. Hewitt, J. Schimmel, R. Prevo, C. Alli, A. Ferdinand, C. Bell, P. Blencowe, C. Bot, M. Calder, M. Charles, J. Curry, T. Ekwuru, K. Ewings, W. Krajewski, E. MacDonald, H. McCarron, L. Pang, C. Pedder, L. Rigoreau, M. Swarbrick, E. Wheatley, S. Willis, A. C. Wong, A. Nussenzweig, M. Tijsterman, A. Tutt, S. J. Boulton, G. S. Higgins, S. J. Pettitt, G. C. M. Smith, C. J. Lord, Poltheta inhibitors elicit BRCA-gene synthetic lethality and target PARP inhibitor resistance. Nat Commun 12, 3636 (2021).

26. R. Ceccaldi, B. Rondinelli, A. D. D’Andrea, Repair Pathway Choices and Consequences at the Double-Strand Break. Trends Cell Biol 26, 52–64 (2016).

27. T. A. Yap, G. I. Shapiro, *Targeting the DNA Damage Response for Cancer Therapy* (Cancer treatment and research, Springer, 2023), vol. 186.

28. K. Nakamura, H. Hayashi, R. Kawano, M. Ishikawa, E. Aimono, T. Mizuno, H. Kuroda, Y. Kojima, N. Niikura, A. Kawanishi, K. Takeshita, S. Suzuki, S. Ueno, K. Okuwaki, J. Sasaki, M. Yamaguchi, K. Masuda, T. Chiyoda, W. Yamagami, C. Okada, S. Nohara, S. Tanishima, H. Nishihara, BRCA1/2 reversion mutations in a pan-cancer cohort. Cancer Sci 115, 635–647 (2024).

29. K. Fugger, G. Hewitt, S. C. West, S. J. Boulton, Tackling PARP inhibitor resistance. Trends Cancer 7, 1102–1118 (2021).

30. W. Fried, M. Tyagi, L. Minakhin, G. Chandramouly, T. Tredinnick, M. Ramanjulu, W. Auerbacher, M. Calbert, T. Rusanov, T. Hoang, N. Borisonnik, R. Betsch, J. J. Krais, Y. Wang, U. M. Vekariya, J. Gordon, G. Morton, T. Kent, T. Skorski, N. Johnson, W. Childers, X. S. Chen, R. T. Pomerantz, Discovery of a small-molecule inhibitor that traps Poltheta on DNA and synergizes with PARP inhibitors. Nat Commun 15, 2862 (2024).

31. M. Bubenik, P. Mader, P. Mochirian, F. Vallee, J. Clark, J. F. Truchon, A. L. Perryman, V. Pau, I. Kurinov, K. E. Zahn, M. E. Leclaire, R. Papp, M. C. Mathieu, M. Hamel, N. M. Duffy, C. Godbout, M. Casas-Selves, J. P. Falgueyret, P. S. Baruah, O. Nicolas, R. Stocco, H. Poirier, G. Martino, A. B. Fortin, A. Roulston, A. Chefson, S. Dorich, M. St-Onge, P. Patel, C. Pellerin, S. Ciblat, T. Pinter, F. Barabe, M. El Bakkouri, P. Parikh, C. Gervais, A. Sfeir, Y. Mamane, S. J. Morris, W. C. Black, F. Sicheri, M. Gallant, Identification of RP-6685, an Orally Bioavailable Compound that Inhibits the DNA Polymerase Activity of Poltheta. J Med Chem 65, 13198–13215 (2022).

32. W. Feng, L. Liu, L. Li, P. Du, Z. Yuan, J. Yuan, C. Huang, Z. Qin, Design and discovery of POLQ helicase domain inhibitors by virtual screening and machine learning. Medicinal Chemistry Research 34, 1377–1391 (2025).

33. F. Ito, Z. Li, L. Minakhin, G. Chandramouly, M. Tyagi, R. Betsch, J. J. Krais, B. Taberi, U. Vekariya, M. Calbert, T. Skorski, N. Johnson, X. S. Chen, R. T. Pomerantz, Structural basis for a Poltheta helicase small-molecule inhibitor revealed by cryo-EM. Nat Commun 15, 7003 (2024).

34. T. D. Bazan Russo, C. Mujacic, E. Di Giovanni, M. C. Vitale, C. Ferrante Bannera, U. Randazzo, S. Contino, M. Bono, V. Gristina, A. Galvano, A. Perez, G. Badalamenti, A. Russo, V. Bazan, L. Incorvaia, Poltheta: emerging synthetic lethal partner in homologous recombination-deficient tumors. Cancer Gene Ther 31, 1619–1631 (2024).

35. J. Schimmel, N. Munoz-Subirana, H. Kool, R. van Schendel, S. van der Vlies, J. A. Kamp, F. M. S. de Vrij, S. A. Kushner, G. C. M. Smith, S. J. Boulton, M. Tijsterman, Modulating mutational outcomes and improving precise gene editing at CRISPR-Cas9-induced breaks by chemical inhibition of end-joining pathways. Cell Rep 42, 112019 (2023).

36. A. Pallaseni, E. M. Peets, G. Girling, L. Crepaldi, I. Kuzmin, M. Moor, N. Munoz-Subirana, J. Schimmel, O. Sercin, B. R. Mardin, M. Tijsterman, H. Peterson, M. Kosicki, L. Parts, The interplay of DNA repair context with target sequence predictably biases Cas9-generated mutations. Nat Commun 15, 10271 (2024).

37. D. D. G. Owens, A. Caulder, V. Frontera, J. R. Harman, A. J. Allan, A. Bucakci, L. Greder, G. F. Codner, P. Hublitz, P. J. McHugh, L. Teboul, M. de Bruijn, Microhomologies are prevalent at Cas9-induced larger deletions. Nucleic Acids Res 47, 7402–7417 (2019).

38. B. Yuan, C. Bi, Y. Tian, J. Wang, Y. Jin, K. Alsayegh, M. Tehseen, G. Yi, X. Zhou, Y. Shao, F. V. Romero, W. Fischle, J. C. Izpisua Belmonte, S. Hamdan, Y. Huang, M. Li, Modulation of the microhomology-mediated end joining pathway suppresses large deletions and enhances homology-directed repair following CRISPR-Cas9-induced DNA breaks. BMC Biol 22, 101 (2024).

39. G. Cullot, E. J. Aird, M. F. Schlapansky, C. D. Yeh, L. van de Venn, I. Vykhlyantseva, S. Kreutzer, D. Mailander, B. Lewkow, J. Klermund, C. Montellese, M. Biserni, F. Aeschimann, C. Vonarburg, H. Gehart, T. Cathomen, J. E. Corn, Genome editing with the HDR-enhancing DNA-PKcs inhibitor AZD7648 causes large-scale genomic alterations. Nat Biotechnol 43, 1778–1782 (2025).

40. L. Magraner-Pardo, W. Kerrison, D. B. Krastev, R. Alcraft, H. Xiao, R. Brough, F. Song, S. Choi, A. Gulati, M. Rodrigues, Reversion mutations define minimal BRCA1/2 requirements for therapy resistance. bioRxiv, 2026.2005. 2022.727163 (2026).

41. A. Drean, C. T. Williamson, R. Brough, I. Brandsma, M. Menon, A. Konde, I. Garcia-Murillas, H. N. Pemberton, J. Frankum, R. Rafiq, N. Badham, J. Campbell, A. Gulati, N. C. Turner, S. J. Pettitt, A. Ashworth, C. J. Lord, Modeling Therapy Resistance in BRCA1/2-Mutant Cancers. Mol Cancer Ther 16, 2022–2034 (2017).

42. S. J. Pettitt, D. B. Krastev, I. Brandsma, A. Drean, F. Song, R. Aleksandrov, M. I. Harrell, M. Menon, R. Brough, J. Campbell, J. Frankum, M. Ranes, H. N. Pemberton, R. Rafiq, K. Fenwick, A. Swain, S. Guettler, J. M. Lee, E. M. Swisher, S. Stoynov, K. Yusa, A. Ashworth, C. J. Lord, Genome-wide and high-density CRISPR-Cas9 screens identify point mutations in PARP1 causing PARP inhibitor resistance. Nat Commun 9, 1849 (2018).

43. J. H. L. Fok, A. Ramos-Montoya, M. Vazquez-Chantada, P. W. G. Wijnhoven, V. Follia, N. James, P. M. Farrington, A. Karmokar, S. E. Willis, J. Cairns, J. Nikkila, D. Beattie, G. M. Lamont, M. R. V. Finlay, J. Wilson, A. Smith, L. O. O’Connor, S. Ling, S. E. Fawell, M. J. O’Connor, S. J. Hollingsworth, E. Dean, F. W. Goldberg, B. R. Davies, E. B. Cadogan, AZD7648 is a potent and selective DNA-PK inhibitor that enhances radiation, chemotherapy and olaparib activity. Nat Commun 10, 5065 (2019).

44. R. van Schendel, J. Schimmel, M. Tijsterman, SIQ: easy quantitative measurement of mutation profiles in sequencing data. NAR Genom Bioinform 4, lqac063 (2022).

45. W. Feng, D. A. Simpson, J. Carvajal-Garcia, B. A. Price, R. J. Kumar, L. E. Mose, R. D. Wood, N. Rashid, J. E. Purvis, J. S. Parker, D. A. Ramsden, G. P. Gupta, Genetic determinants of cellular addiction to DNA polymerase theta. Nat Commun 10, 4286 (2019).

46. D. W. Wyatt, W. Feng, M. P. Conlin, M. J. Yousefzadeh, S. A. Roberts, P. Mieczkowski, R. D. Wood, G. P. Gupta, D. A. Ramsden, Essential Roles for Polymerase theta-Mediated End Joining in the Repair of Chromosome Breaks. Mol Cell 63, 662–673 (2016).

47. R. Roy, J. Chun, S. N. Powell, BRCA1 and BRCA2: different roles in a common pathway of genome protection. Nat Rev Cancer 12, 68–78 (2011).

48. A. Khalizieva, S. C. Moser, P. Bouwman, J. Jonkers, BRCA1 and BRCA2: from cancer susceptibility to synthetic lethality. Genes Dev 39, 86–108 (2025).

49. S. C. Moser, J. Jonkers, Thirty Years of BRCA1: Mechanistic Insights and Their Impact on Mutation Carriers. Cancer Discov 15, 461–480 (2025).

50. R. Huang, P. K. Zhou, DNA damage repair: historical perspectives, mechanistic pathways and clinical translation for targeted cancer therapy. Signal Transduct Target Ther 6, 254 (2021).

51. L. Ma, W. Chen, M. Yang, S. Ha, S. Xiong, J. Zhu, H. Xiang, G. Luo, Discovery and Proof of Concept of Potent Dual Poltheta/PARP Inhibitors for Efficient Treatment of Homologous Recombination-Deficient Tumors. J Med Chem 67, 3606–3625 (2024).

52. L. Jiang, J. Li, L. Liu, M. Li, W. Li, Z. Li, S. Qian, M. Shi, J. Dai, C. Ao, ZMS-6659, a selective Polθ helicase inhibitor, demonstrates anti-tumor activity as monotherapy and synergy effect with PARP inhibitors and topoisomerase inhibitors. bioRxiv, 2025.2004. 2019.649634 (2025).

53. Y. Wang, A. J. Bernhardy, C. Cruz, J. J. Krais, J. Nacson, E. Nicolas, S. Peri, H. van der Gulden, I. van der Heijden, S. W. O’Brien, Y. Zhang, M. I. Harrell, S. F. Johnson, F. J. Candido Dos Reis, P. D. Pharoah, B. Karlan, C. Gourley, D. Lambrechts, G. Chenevix-Trench, H. Olsson, J. J. Benitez, M. H. Greene, M. Gore, R. Nussbaum, S. Sadetzki, S. A. Gayther, S. K. Kjaer, I. kConFab, A. D. D’Andrea, G. I. Shapiro, D. L. Wiest, D. C. Connolly, M. B. Daly, E. M. Swisher, P. Bouwman, J. Jonkers, J. Balmana, V. Serra, N. Johnson, The BRCA1-Delta11q Alternative Splice Isoform Bypasses Germline Mutations and Promotes Therapeutic Resistance to PARP Inhibition and Cisplatin. Cancer Res 76, 2778–2790 (2016).

54. T. Yap, N. Lakhani, M. Barve, E. Hamilton, B. Bashir, K. Mackay, S. Skelton, B. Harrop, N. Little, G. Langford, 924MO First data disclosure of the first-in-class DNA polymerase theta inhibitor, ART6043, as monotherapy and in combination with olaparib, in patients with molecularly-selected advanced solid tumors. Annals of Oncology 36, S604–S605 (2025).

55. W. McLaren, L. Gil, S. E. Hunt, H. S. Riat, G. R. Ritchie, A. Thormann, P. Flicek, F. Cunningham, The Ensembl Variant Effect Predictor. Genome Biol 17, 122 (2016).

56. K. Wang, M. Li, H. Hakonarson, ANNOVAR: functional annotation of genetic variants from high-throughput sequencing data. Nucleic Acids Res 38, e164 (2010).

57. J. R. Conway, A. Lex, N. Gehlenborg, UpSetR: an R package for the visualization of intersecting sets and their properties. Bioinformatics 33, 2938–2940 (2017).

